# Social location updating and step-and-tune familiarity coding in dorsal hippocampal CA2

**DOI:** 10.64898/2026.12.11.773225

**Authors:** Jia-Li Long, Yu-Ming Sun, Shu-Yi Hu, Rong Zhang, Xing Cai, Li Lu

**Affiliations:** State Key Laboratory of Genetic Evolution & Animal Models, and Key Laboratory of Animal Models & Human Disease Mechanisms of Yunnan Province, Kunming Institute of Zoology, Chinese Academy of Sciences, Kunming, Yunnan 650201, China; Kunming College of Life Science, University of Chinese Academy of Sciences, Kunming, Yunnan 650204, China; National Resource Center for Non-Human Primates, Kunming Primate Research Center, and National Research Facility for Phenotypic & Genetic Analysis of Model Animals (Primate Facility), Kunming Institute of Zoology, Chinese Academy of Sciences, Kunming, Yunnan 650107, China

**Keywords:** social memory, dorsal hippocampal CA2, social familiarity, social location updating, population coding, female rats

## Abstract

Social behavior requires updating conspecific locations and tracking familiarity across encounters, but how hippocampal CA2 supports these functions remains unclear. We recorded dorsal CA1 and CA2 neurons in freely moving female rats during social-relocation and dynamic multi-target tasks. Social relocation induced spatially focused firing-rate adjustments without detectable task-specific global reorganization. CA2 preferentially amplified activity near the relocated conspecific, whereas CA1 showed a slight opposing modulation. Although CA2 novelty-related firing declined rapidly with repeated encounters, population decoding distinguished novel from familiar encounters and discriminated between different familiar states. Decoding gains were larger for comparisons involving novelty, revealing a step-and-tune organization that generalized across changing social partners. These findings show that dorsal CA2 population activity supports both social location updating and familiarity coding, combining categorical novelty detection with finer discrimination among familiar states. This combination suits a social world in which both locations and relationships change.

## Introduction

Social memory develops across encounters separated in space and time. A conspecific first encountered in one location may later reappear elsewhere, while repeated contact transforms that individual from novel to familiar. Remembering others therefore requires neural representations that update social locations while retaining information about identity and accumulated experience. The dorsal hippocampus is well positioned to support these operations, but how CA1 and CA2 representations accommodate spatial updating and the emergence of familiarity remains unclear.

CA1 and CA2 exhibit distinct spatial and temporal coding properties that may support these demands. CA1 provides a flexible spatial framework that reorganizes as environmental and behavioral conditions change (1–3). CA2 also exhibits spatial tuning and sensitivity to contextual change (4), but its representations decorrelate markedly over time even within unchanged environments (5–7). CA2 inputs additionally support the sequential organization of CA1 time cells (8), raising the possibility that CA2 helps organize hippocampal representations across time. Both regions also carry social information. CA1 neurons encode the allocentric positions of others during largely stationary observation (9–12) and egocentric social vectors during free interaction (13). Complementing these spatial representations, CA2 has a well-established causal role in social recognition: its activity is necessary for social memory (14, 15), as is its projection to ventral CA1 (16). Social stimuli can also reshape CA2 spatial representations (17), with social odors providing an important sensory contribution (18). Beyond online encoding, CA2 sharp-wave ripples and sleep-associated inputs support social-memory consolidation (19, 20), and adult-born dentate granule cells recruit inhibitory interneurons to gate this process (21, 22). CA2 therefore contributes to both the online representation of social information and its retention over time.

Repeated encounters provide a direct means of examining how these representations evolve. Despite relatively weak spatial selectivity, CA2 population activity distinguishes novel from familiar conspecifics, with further work revealing distinct population geometries for novel individuals and familiar littermates (23, 24). Novel conspecifics were represented in a lower-dimensional geometry suited to generalization, whereas familiar littermates engaged a higher-dimensional geometry capable of supporting individual-specific memory. Boyle et al.’s model further predicted representational states at intermediate degrees of familiarity, but these states were not directly measured across successive encounters. It therefore remains unclear whether repeated encounters produce a gradual transformation, a categorical novelty-to-familiarity transition, or an initial transition followed by finer differentiation within the familiar regime. Recordings during encounters with multiple conspecifics have also revealed coding of identity, sex, and strain in ventral CA1 (25), emphasizing the multidimensional nature of social representations in changing social environments. For dorsal CA1 and CA2, it remains unknown how successive encounters are represented when a social target changes location and familiarity accumulates. Of particular interest is whether CA2 retains information about familiarity after the novelty-related firing response has diminished, and whether such information remains detectable across changes in social partners.

Here, we recorded single-unit activity in dorsal CA1 and CA2 of freely moving female rats as they encountered social and nonsocial targets across changing locations and repeated exposures. By accounting for baseline spatial and temporal dynamics, we examined how social location updating and familiarity are represented.

## Results

### Distinct spatial and temporal coding properties of dorsal CA1 and CA2 in female rats

We chronically implanted tetrodes targeting dorsal hippocampal CA1 and CA2 in female Long-Evans rats (Fig. 1A). CA1 recording sites were concentrated in the proximal half of CA1, which is preferentially innervated by CA2 (26). Recording sites were verified post hoc with Nissl staining in all animals (Fig. S1A, B), and CA2 boundaries were confirmed by PCP4 immunofluorescence (27) at corresponding anatomical levels in three separate rats (Fig. S1C). Data were obtained from 42 CA1 recording sites in eight rats and 20 CA2 sites in a partially overlapping cohort of eight rats.

**Figure 1.**
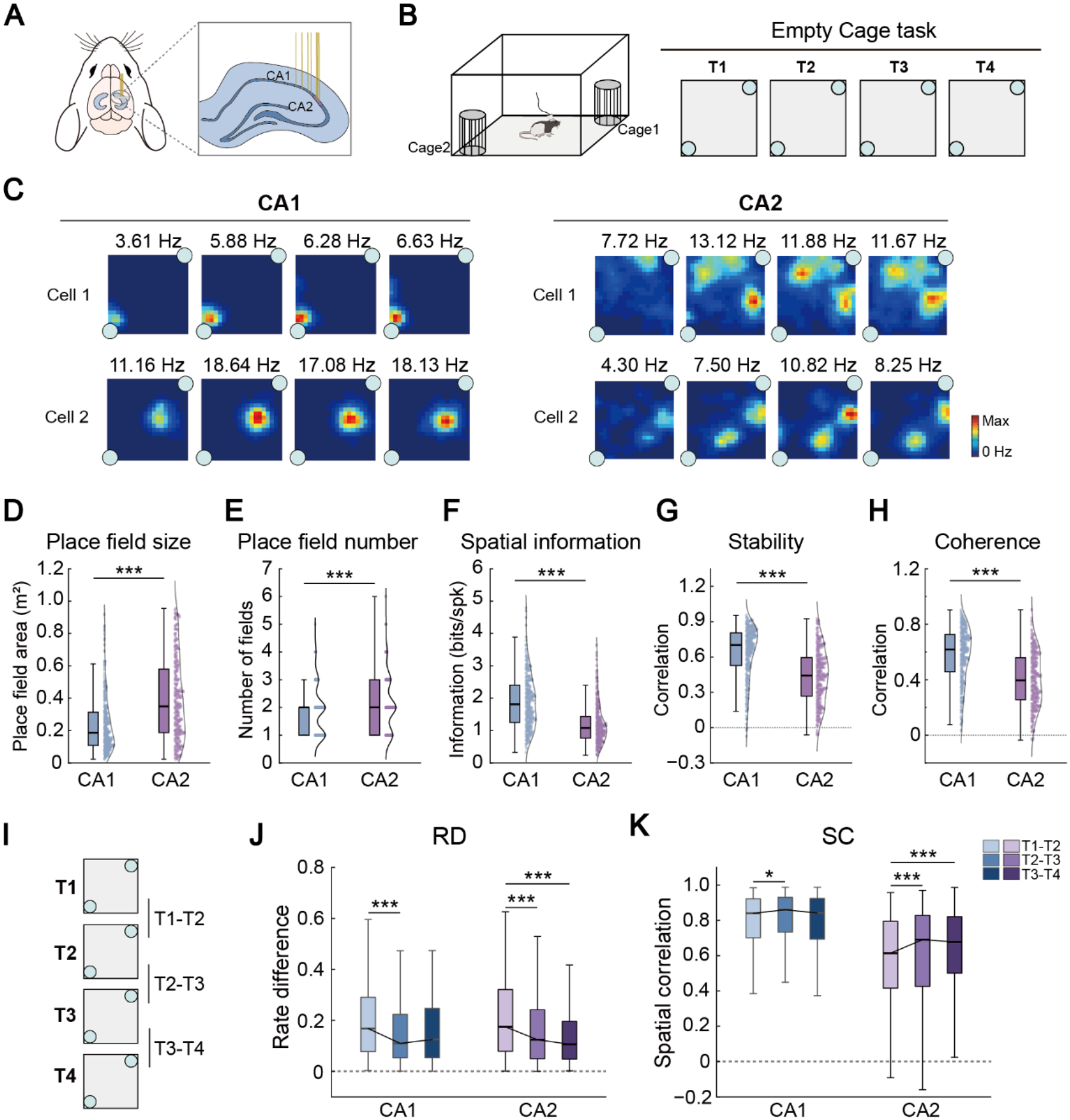
Distinct spatial and temporal coding properties of dorsal CA1 and CA2 in female rats. **A.** Schematic of tetrode recording targets in proximal CA1 and CA2 in the dorsal hippocampus. **B.** Schematic of the Empty Cage (EC) task, comprising four consecutive 10-min trials (T1–T4) in an open-field arena containing two empty wire cages in diagonally opposite corners. **C.** Representative spatial firing-rate maps of individual CA1 (left) and CA2 (right) pyramidal neurons across T1–T4. Numbers above the maps indicate peak firing rates. **D–H.** Raincloud plots comparing spatial tuning properties between CA1 and CA2 pyramidal cells: Place field size (**D**), number of place fields (**E**), Spatial information content (**F**), spatial stability (**G**), and spatial coherence (**H**). Mann-Whitney U tests, Place field size: *U* = 25091, *P* < 0.001; number of place fields: *U* = 32869, *P* < 0.001; Spatial information content: *U* = 19213, *P* < 0.001; spatial stability: *U* = 19627, *P* < 0.001; spatial coherence: *U* = 20043, *P* < 0.001. The complete EC dataset comprised 301 active CA1 and 263 active CA2 pyramidal neurons. **I.** Schematic of the adjacent-trial comparisons (T1-T2, T2-T3, and T3-T4) used to assess representational drift. **J.** Global rate difference (RD) between adjacent trials for active CA1 and CA2 pyramidal neurons. Two-way mixed ANOVA, subregion, F (1, 562) = 0.875, *P* = 0.350; time, F (2, 1124) = 19.841, *P* < 0.001; subregion × time, F (2, 1124) = 4.748, *P* = 0.009. **K**. Spatial correlation (SC) between adjacent trials for CA1 and CA2 pyramidal cells. subregion, F (1, 508) = 94.957, *P* < 0.001; time, F (2, 1016) = 9.846, *P* < 0.001; subregion × time, F (2, 1016) = 4.204, *P* = 0.015. Significance markers: *, *P* < 0.05, **, *P* < 0.01, ***, *P* < 0.001.

We first examined the spatial coding properties of dorsal CA1 and CA2 using the empty-cage (EC) paradigm, in which rats freely explored a 1 m × 1 m open arena containing two empty cages in opposite corners across four 10-min trials (Fig. 1B). Compared with CA1 place cells, CA2 place cells had more and larger place fields (Fig. 1C–E), encoded less spatial information per spike (Fig. 1F), and exhibited lower spatial stability and coherence (Fig. 1G, H). These findings are consistent with previous observations made primarily in male rodents, indicating that this subregional organization of hippocampal spatial coding is also present in female rats (5, 7, 17).

Beyond these spatial properties, CA2 representations exhibited pronounced temporal dynamics, consistent with evidence that hippocampal spatial firing patterns change with time and repeated experience (28–32). Population vector correlation (PVC) relative to T1 decreased across subsequent trials in both CA1 and CA2, with stronger decorrelation in CA2 (Fig. S2A, B), consistent with previous reports of CA2 temporal dynamics in male rats (5–7). Spatial correlation (SC) declined more steeply across trial intervals in CA2 than in CA1, whereas global rate difference (RD) showed no detectable subregional difference (Fig. S2C, D), suggesting that the stronger CA2 population decorrelation was more closely associated with spatial reorganization of place-field firing than with global firing-rate changes.

This temporal instability was most pronounced during the first trial transition, T1-T2 (Fig. 1I). In CA2, SC increased and RD decreased from T1-T2 to subsequent trial pairs (Fig. 1J, K). CA1 showed a similar early adjustment between T1-T2 and T2-T3. Thus, hippocampal representations showed pronounced early adjustments followed by relative stabilization with repeated exposure, even in a familiar environment, providing a critical baseline for distinguishing relocation-related changes from drift during repeated exploration alone.

### Social location updates elicit local firing-rate modulation in CA1 and CA2

Having established baseline temporal dynamics, we next asked whether target relocation elicits representational changes beyond ongoing trial-related drift. We compared object-relocation (OR) and social-relocation (SR) tasks (Fig. 2A, B). A toy rat or an unfamiliar conspecific occupied the bottom-left cage in T1 and T2, moved to the top-right cage in T3, and returned to the bottom-left cage in T4. Interaction zones were defined as areas within 6 cm of each cage perimeter with Zone 1 (Z1) surrounding the top-right cage and Zone 2 (Z2) surrounding the bottom-left cage (Fig. 2C). Each 10-min trial comprised 4 min of spontaneous exploration followed by 6 min of food-motivated foraging. Analyses focused on T1–T3 to capture the first relocation event.

**Figure 2.**
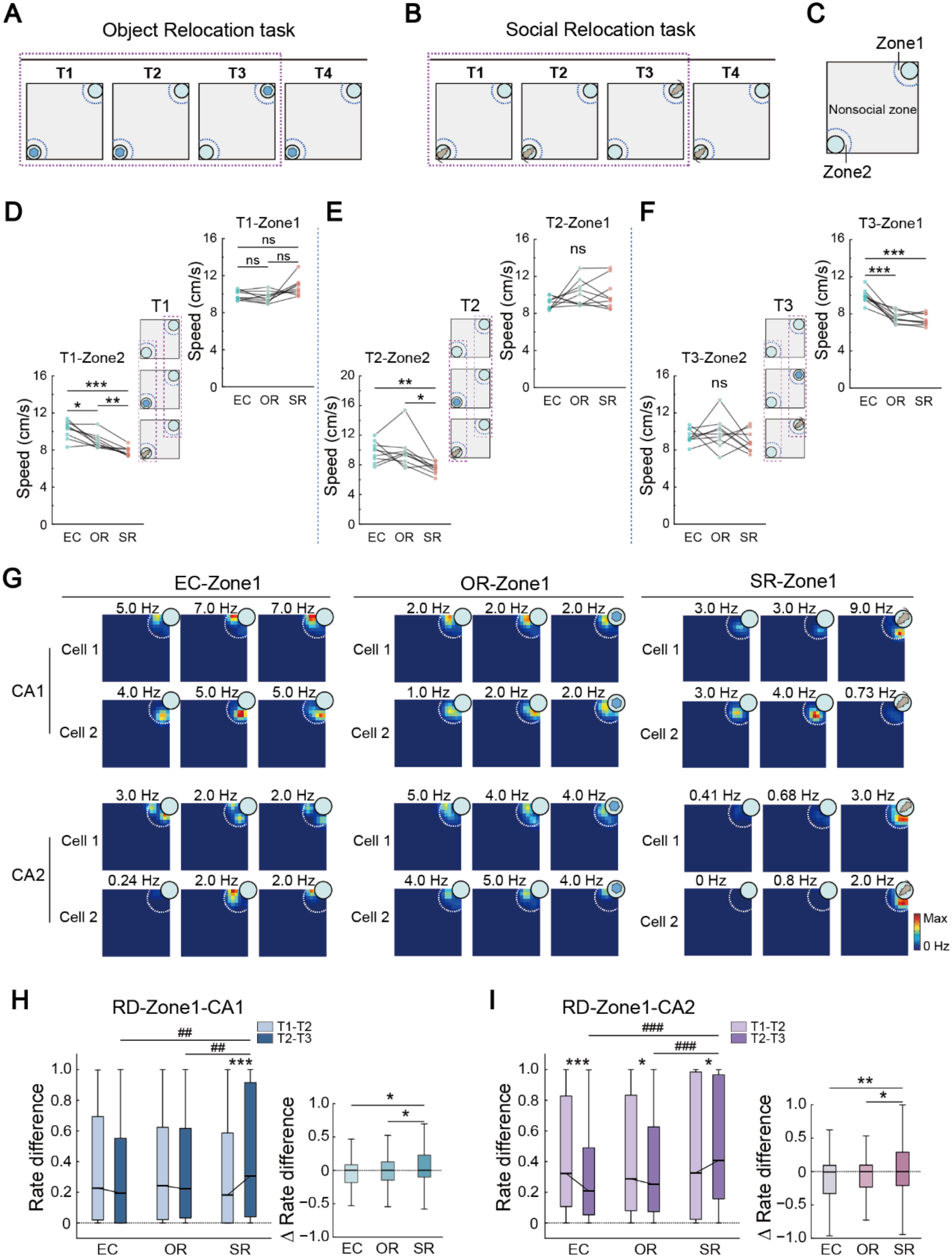
Social location updates elicit local firing-rate modulation in CA1 and CA2. **A.** Schematic of the Object Relocation (OR) task. A toy rat was placed in Cage 2 during T1 and T2, relocated to Cage 1 in T3, and returned to Cage 2 in T4. **B.** Schematic of the Social Relocation (SR) task. An initially unfamiliar conspecific was presented using the same relocation sequence as in OR. **C.** Definition of regions of interest. Zone 1 and Zone 2 denote the areas within 6 cm of the perimeters of Cage 1 (top right) and Cage 2 (bottom left), respectively; the remaining arena was designated the nonsocial zone. **D–F**. Average locomotor speeds in Zone 2 (lower left) and Zone 1 (upper right) during T1 **(D)**, T2 **(E)**, and T3 **(F)** under EC, OR, and SR conditions. Lines represent individual rats. One-way repeated-measures ANOVA, 9 rats, T1: Zone 1, F (2, 16) = 4.929, *P* = 0.045; Zone 2, F (2, 16) = 29.95, *P* < 0.001; T2: Zone 1, F (2, 16) = 2.024, *P* = 0.174; Zone 2, F (2, 16) = 8.322, *P* = 0.006; T3: Zone 1, F (2, 16) = 53.46, *P* < 0.001; Zone 2, F (2, 16) = 1.030, *P* = 0.356. **G**. Representative spatial firing-rate maps of CA1 (top) and CA2 (bottom) pyramidal neurons across T1–T3 under EC, OR, and SR conditions, illustrating activity around Zone 1. Numbers above the maps indicate peak firing rates; colors range from 0 Hz to the maximum rate in each map. **H.** Local rate modulation in CA1. Left: RD within Zone 1 for the T1-T2 and T2-T3 trial pairs under EC, OR, and SR conditions. Two-way mixed-design ANOVA, task, F (2, 1501) = 1.065, *P* = 0.345; relocation, F (1, 1501) = 0.655, *P* = 0.419; task × relocation interaction, F (2, 1501) = 10.439, *P* < 0.001. Right: changes in RD (ΔRD, T2-T3 RD minus T1-T2 RD) across three experiments. Kruskal-Wallis test, H (2) = 9.234, *P* = 0.010. **I.** Corresponding analyses for CA2. Left: task, F (2, 1040) = 9.830, *P* < 0.001; relocation, F (1, 1040) = 5.301, *P* = 0.022; task × relocation, F (2, 1040) = 10.286, *P* < 0.001. Right: H (2) = 11.20, *P* = 0.004. OR dataset comprised 584 active CA1 and 408 active CA2 pyramidal neurons; SR dataset comprised 619 active CA1 and 372 active CA2 pyramidal neurons. Significance markers: within-group: *, *P* < 0.05, **, *P* < 0.01, ***, *P* < 0.001; between-group: ##, P < 0.01; ###, P < 0.001; ns, not significant.

Both targets elicited exploratory behavior, with slower movement around the target relative to EC (Fig. 2D–F). However, analysis of population activity across the entire arena over the full 10-min trials revealed no detectable task-specific reorganization following target relocation in either region (Fig. S3A). Overall SC remained high (> 0.5) (33) and increased from T1-T2 to T2-T3, accompanied by a decrease in normalized RD (Fig. S3B–E). Neither metric showed a significant condition-by-trial-pair interaction, providing no evidence that these temporal patterns differed among EC, OR, and SR.

By contrast, restricting the analysis to the initial 4-min exploration period revealed clear local responses. We examined firing rates in Z1, Z2, and the remaining nonsocial area across all active pyramidal neurons. Following social relocation, both CA1 and CA2 showed pronounced rate modulation at the target’s new location in Z1 (Fig. 2G). Local RD did not differ significantly across tasks before relocation (T1-T2) but increased selectively in SR across T2-T3. The net change in RD (ΔRD, T2-T3 minus T1-T2) was significantly greater in SR than in either EC or OR in both CA1 (Fig. 2H) and CA2 (Fig. 2I). This interaction was absent in Z2, which surrounded the original cage location, and in the remaining nonsocial area (Fig. S3F–I), ruling out nonspecific or globally distributed responses and pinning the adjustment to the social target’s new position. In sum, the data support a spatially focused updating mechanism in which CA1 and CA2 encode the social target’s relocation through local firing-rate modulation, without accompanying task-specific global reorganization.

### Social location updates elicit CA2 amplification alongside slight CA1 suppression

Previous studies have shown that social stimuli elicit stronger population-level responses in CA2 than in CA1, implicating CA2 in social processing (17, 18). We next asked whether CA1 and CA2 employ different population-coding strategies during social relocation. We examined the direction of firing-rate adjustments using the signed rate modulation index (RMI) in both target zones across the T2-T3 transition (Fig. 3A). At Z1, SR shifted the CA2 RMI distribution toward positive values relative to both EC and OR, whereas CA1 showed no significant shift relative to EC, yielding a significant subregion-by-condition interaction (Fig. 3B). Neither region showed significant condition-dependent RMI differences at Z2 (Fig. 3C).

**Figure 3.**
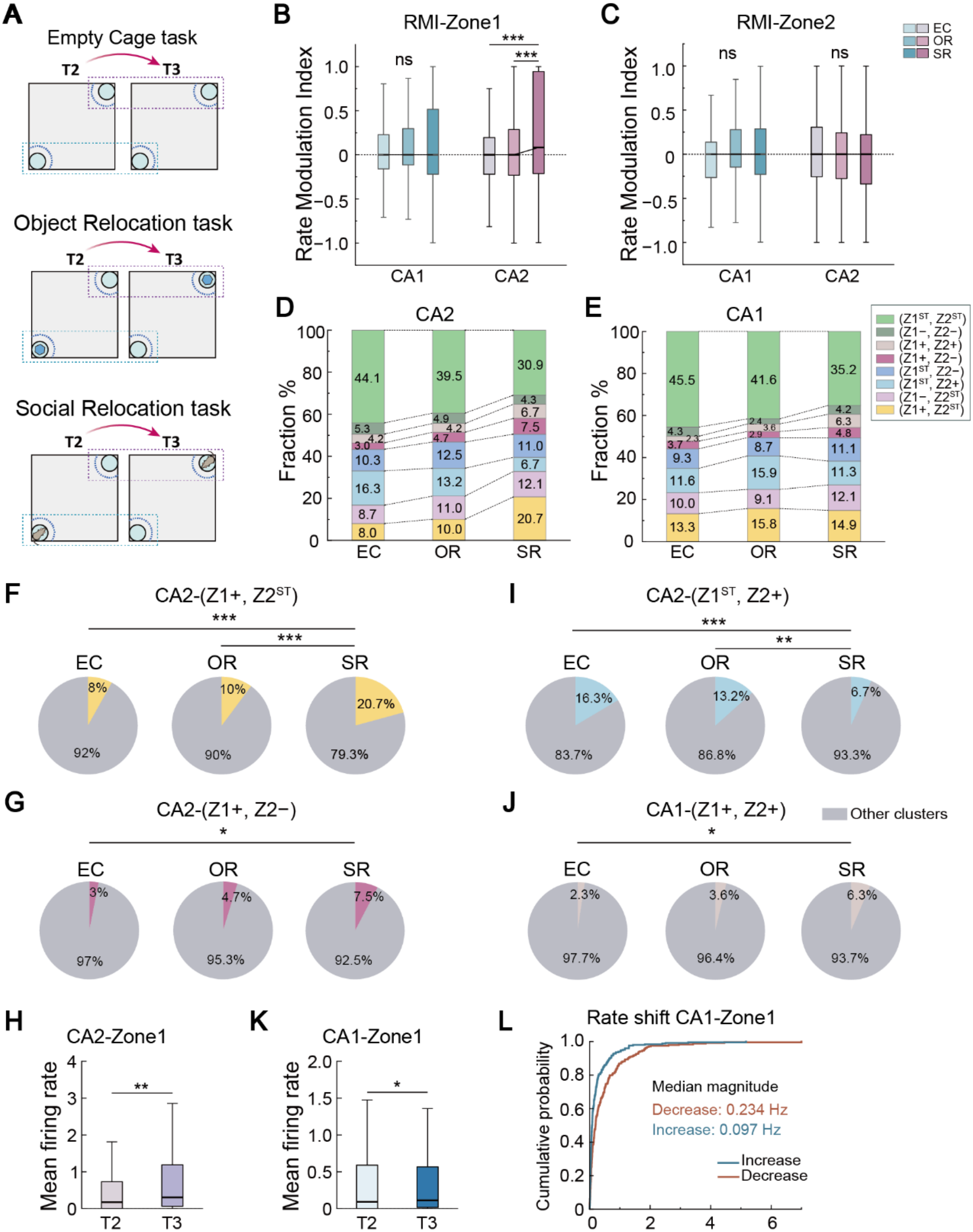
Social location updates elicit CA2 amplification alongside slight CA1 suppression. **A.** Schematic illustrating the calculation of the signed rate modulation index (RMI) at the new target location (Zone 1) and original location (Zone 2) across the T2-T3 relocation transition. **B, C.** RMI values in Zone 1 **(B)** and Zone 2 **(C)** for CA1 and CA2 pyramidal neurons under EC, OR, and SR conditions. Two-way ANOVA, Zone 1, subregion, F (1, 2541) = 0.008, *P* = 0.928; task, F (2, 2541) = 13.459, *P* < 0.001; subregion × task interaction, F (2, 2541) = 4.242, *P* = 0.015. Zone 2, subregion, F (1, 2541) = 1.745, *P* = 0.187; task, F (2, 2541) = 2.015, *P* = 0.134; subregion × task, F (2, 2541) = 2.225, *P* = 0.108. **D, E.** Distributions of eight functional subpopulations identified by unsupervised k-means clustering of RMI profiles across tasks, shown for CA2 **(D)** and CA1 **(E)**, with pie panels (**F**, **G**, **I**, **J**) showing the same fractions alongside pairwise statistics. Cluster labels indicate the predominant modulation pattern in each zone: increased (+), decreased (−), or relatively stable (ST) firing. **F.** Proportions of CA2 neurons assigned to the (Z1+, Z2^ST^) subpopulation under EC, OR, and SR conditions: EC, 21/263; OR, 41/408; SR, 77/372; χ² (2) = 27.796, *P* < 0.001. **G.** Proportions of CA2 neurons assigned to the (Z1+, Z2−) subpopulation: EC, 8/263; OR, 19/408; SR, 28/372; χ² (2) = 6.714, *P* = 0.035. **H.** Mean firing rates of CA2 pyramidal neurons within Zone 1 increased from T2 to T3 during SR. Wilcoxon signed-rank test, Z = 2.61, *P* = 0.009. **I.** Proportions of CA2 neurons assigned to the (Z1 ^ST^, Z2+) subpopulation: EC, 43/263; OR, 54/408; SR, 25/372; χ² (2) = 15.367, *P* < 0.001. **J.** Proportions of CA1 neurons assigned to the (Z1+, Z2+) subpopulation: EC, 7/301; OR, 21/584; SR, 39/619; χ² (2) = 9.172, *P* = 0.010. **K.** Mean firing rates of CA1 pyramidal neurons within Zone 1 decreased from T2 to T3 during SR. Wilcoxon signed-rank test, Z = −2.26, *P* = 0.024. **L.** Cumulative distributions of absolute firing-rate changes in Zone 1 from T2 to T3 (|FR_T3 − FR_T2|) for CA1 neurons showing increased (blue, *n* = 251) or decreased (red, *n* = 245) firing during SR. Each neuron contributed one value, and each distribution was normalized within its respective group. Median absolute changes were 0.097 Hz for increases and 0.234 Hz for decreases. Kolmogorov-Smirnov test, D = 0.229, *P* < 0.001. Significance markers: *, *P* < 0.05; **, *P* < 0.01; ***, *P* < 0.001; ns: not significant.

We therefore plotted each CA1 and CA2 neuron by its RMI values in Z1 and Z2 in a two-dimensional space and clustered them using the k-means method. Eight clusters, selected according to the silhouette coefficient (Fig. S3J, K), each displayed a distinct combination of modulation in the two zones (Fig. 3D, E). In CA2, subpopulation distributions did not differ between EC and OR for any cluster (all pairwise χ² tests, n.s.), indicating that the changes below were specific to social relocation. The fraction of neurons with increased Z1 firing and stable Z2 modulation (Z1^+^, Z2^ST^) more than doubled in SR relative to both EC and OR (20.7% vs. 8.0% and 10.1%; Fig. 3F). The fraction with increased Z1 and decreased Z2 firing (Z1^+^, Z2^−^) also increased relative to EC (7.5% vs. 3.0%; Fig. 3G), consistent with previous reports of CA2 conspecific tracking (19). Together, these increases were accompanied by increased mean firing rates at Z1 (Fig. 3H). Conversely, the fraction with stable Z1 and increased Z2 firing (Z1^ST^, Z2^+^) was roughly halved in SR compared with EC and OR (6.7% vs. 16.3% and 13.2%; Fig. 3I). Together, these changes indicate a redistribution of local modulation toward the relocated social target’s new position.

In contrast to the marked increase in Z1 activity in CA2, CA1 subpopulation proportions were largely stable across tasks. No cluster differed between OR and SR, and the fraction jointly up-modulated at both zones (Z1^+^, Z2^+^) increased slightly (2.3% to 6.3%) in SR compared to EC (Fig. 3J). Despite this compositional stability, CA1 firing at Z1 was reduced in SR, with lower firing rates (Fig. 3K) and larger absolute paired rate decreases than increases (Fig. 3L), in the absence of a net directional shift in the normalized RMI distribution. Together, these findings reveal distinct local updating strategies: CA2 preferentially amplified firing around the relocated social target through a marked subpopulation redistribution, whereas CA1 showed a slight suppression of local firing rates without corresponding reorganization of subpopulation membership.

### CA2 combines categorical novelty detection with fine-grained familiarity coding

Having established CA2’s prominent response to social location updates, we next asked whether accumulating social familiarity also contributes to activity changes in CA2. We focused on T1, T2, and T4, during which the target occupied Z2; T3 was excluded because the target was relocated to Z1 (Fig. 4A). Both the conspecific and the object elicited extensive initial investigation, but interaction time was markedly reduced in T2 and T4 (Fig. 4B), indicating rapid attenuation after the initial 10-min exposure. This decline was faster than the gradual habituation seen with repeated 1-min exposures (14, 34, 35), and an independent unimplanted cohort tested with 5-min trials habituated at an intermediate rate (Fig. S4A, B), suggesting that the prolonged 10-min format, with its greater number of interaction bouts, accelerates habituation within a single exposure.

**Figure 4.**
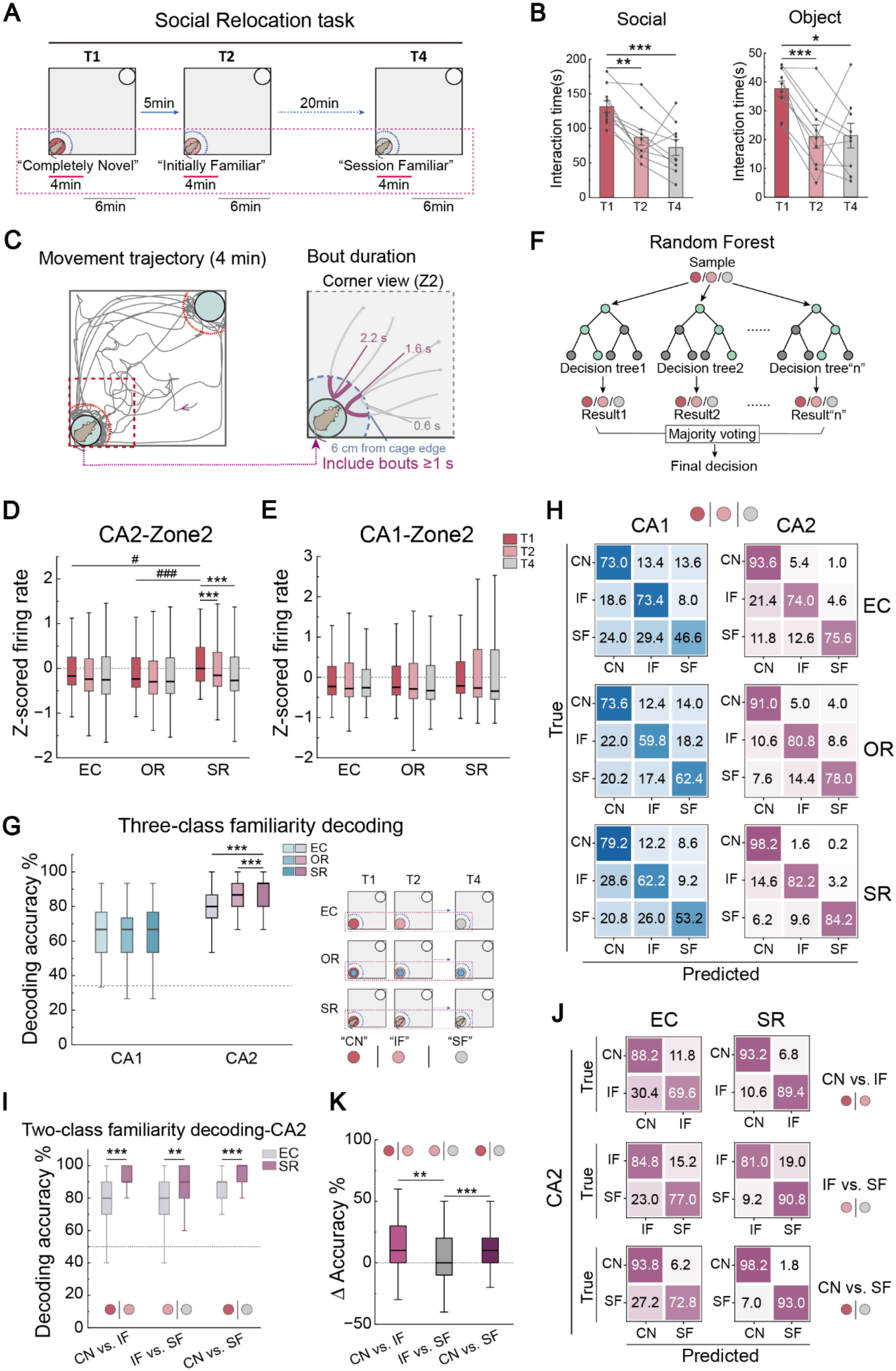
CA2 combines categorical novelty detection with fine-grained familiarity coding. **A.** SR trials used to assess familiarity decoding. The target remained at Z2 in T1, T2, and T4; T3 was excluded because the target was relocated. Familiarity states were defined as completely novel (CN, T1), initially familiar (IF, T2), and session familiar (SF, T4). The dashed box indicates that all analyses were restricted to the initial 4-min free-exploration phase of each trial, excluding the subsequent 6-min foraging phase. **B.** Interaction times with the conspecific in SR and the object in OR across T1, T2, and T4. Lines connect paired observations from individual rats. Both targets elicited the greatest interaction during the initial encounter, followed by reduced interaction in subsequent trials. Repeated-measures one-way ANOVA, SR, F (2, 18) = 18.30, *P* < 0.001, 10 rats; OR, F (2, 16) = 8.662, *P* = 0.009, 9 rats. **C.** Interaction-bout selection. Left: representative movement trajectory during the initial 4-min free-exploration period of an SR trial. Right: schematic illustrating bout selection within 6 cm of the cage perimeter in Zone 2. Bouts were defined as continuous interactions within this zone, and only those lasting at least 1 s were included. **D, E.** Z-scored firing rates during Z2 interaction bouts for CA2 **(D)** and CA1 **(E)** neurons in the empty-cage (EC), OR, and SR conditions. Firing rates were z-scored within each trial. CA2 activity was elevated during the initial social encounter in SR and attenuated in subsequent trials, whereas CA1 showed no corresponding condition-dependent pattern. Two-way mixed-design ANOVA, CA2, task, F (2, 1008) = 2.261, *P* = 0.105; familiarity, F (2, 2016) = 5.771, *P* = 0.003; task × familiarity interaction, F (4, 2016) = 3.091, *P* = 0.015. CA1: task, F (2, 1436) = 4.430, *P* = 0.012; familiarity, F (2, 2872) = 3.394, *P* = 0.034; task × familiarity, F (4, 2872) = 0.776, *P* = 0.541. Numbers of neurons: EC, CA1, *n* = 270; CA2, *n* = 257; OR, CA1, *n* = 550; CA2, *n* = 382; SR, CA1, *n* = 619; CA2, *n* = 372. **F.** Random Forest decoding procedure. Pseudo-population activity from sampled interaction bouts was used to train an ensemble of decision trees, whose predictions were combined by majority voting. **G.** Three-class decoding of CN, IF, and SF states from CA1 and CA2 population activity in EC, OR, and SR, based on 100 random-subsampling iterations. The dashed line indicates chance accuracy (33.3%). CA2 decoding accuracy was selectively higher in SR than in the control conditions. The schematics illustrate data-alignment across experimental conditions. Permutation tests, CA1: OR vs. EC, *P* = 0.279; SR vs. EC, *P* = 0.402; SR vs. OR, *P* = 0.413. CA2: OR vs. EC, *P* = 0.097; SR vs. EC, *P* < 0.001; SR vs. OR, *P* < 0.001. Interaction (subregion × task): OR vs. EC, *P* = 0.304; SR vs. EC, *P* = 0.004; SR vs. OR, *P* = 0.017. Numbers of neurons: CA1, EC, *n* = 89; OR, *n* = 81; SR, *n* = 317; CA2, EC, *n* = 83; OR, *n* = 80; SR, *n* = 198. **H.** Row-normalized confusion matrices for three-class decoding in CA1 and CA2, averaged over 100 random-subsampling iterations. Each row shows the distribution of predicted classes for a given true class; diagonal values represent correct classifications. Above-chance diagonal values in CA1 reflect the matched spatial and temporal structure of the pseudo-population sampling; decoding gains relative to EC were not significant in CA1. **I.** Pairwise binary decoding of familiarity states from CA2 activity in SR and the corresponding EC baselines, *n* = 100 iterations. The dashed line indicates chance accuracy (50%). All three comparisons exceeded their matched EC baselines. Permutation tests, CN vs. IF, *P* < 0.001; IF vs. SF, *P* = 0.009; CN vs. SF, *P* < 0.001. **J.** Row-normalized confusion matrices for pairwise CA2 decoding in EC and SR. **K.** Pairwise decoding gains, calculated as SR accuracy minus matched EC accuracy (ΔAccuracy). Gains for comparisons involving CN were greater than the gain for IF vs. SF, whereas the two CN-containing comparisons did not differ detectably. This pattern supports a step-and-tune organization: prominent discrimination of absolute novelty accompanied by finer discrimination between familiar states. Permutation tests, CN-IF vs. IF-SF, *P* = 0.004; CN-SF vs. IF-SF, *P* < 0.001; CN-IF vs. CN-SF, *P* = 0.488. Significance markers: within-group: *, *P* < 0.05, **, *P* < 0.01, ***, *P* < 0.001; between-group: #, P < 0.05; ###, P < 0.001; ns, not significant.

We therefore examined single-cell firing during interaction bouts lasting at least 1 s, thereby excluding incidental pass-bys (Fig. 4C). Firing rates were z-scored within each trial to reduce baseline differences across trials. Consistent with previously reported CA2 social-novelty responses (23), normalized firing was selectively elevated during the first encounter with the conspecific in SR, with no comparable elevation during object encounters in OR. This response declined sharply in T2 and T4 (Fig. 4D), whereas CA1 showed no corresponding task-by-trial interaction (Fig. 4E). CA2 thus exhibited a novelty-detection profile, responding strongly to the first encounter and attenuating rapidly in subsequent familiarization trials.

To test whether CA2 population activity also distinguishes familiarity states, we trained pseudo-population random forest decoders to classify three states defined by prior exposure: completely novel (CN, T1), initially familiar (IF, T2), and session familiar (SF, T4; Fig. 4F). Only sessions with at least five valid bouts per class were included, and equal numbers of bouts were sampled across classes (see Methods). Relative to the matched EC baseline, CA2 showed a significant three-class decoding gain in SR but not in OR, whereas CA1 showed no significant gain in either task (Fig. 4G, H; S5A). Pairwise decoding further showed that all three comparisons exceeded their corresponding EC baselines (Fig. 4I, J; S5B). Notably, IF and SF remained distinguishable even without CN in the comparison set.

Finally, comparison of decoding gains relative to EC (Δ Accuracy) showed that the gains separating CN from IF (ΔCN-IF) and CN from SF (ΔCN-SF) were greater than the gain separating IF from SF (ΔIF-SF), whereas ΔCN-IF and ΔCN-SF did not differ significantly (Fig. 4K; S5C). Together, these findings support a “step-and-tune” organization in which CA2 combines categorical detection of absolute novelty with finer discrimination among familiar states, preserving information about accumulated social experience even after overt interaction and the initial novelty response have subsided.

### CA2 maintains step-and-tune familiarity coding during dynamic multi-target encounters

In changing social environments, familiarity must be tracked across encounters with multiple individuals. We therefore tested whether the step-and-tune coding pattern identified in SR extended to a dynamic social (DS) task with alternating target identities at two fixed locations, Z1 and Z2. The highly familiar target F0 was the conspecific from the preceding day’s SR session, re-exposed for 5 min immediately before DS testing. During T1–T3, a completely novel conspecific (N1, N2, and N3, respectively) was presented alongside a previously encountered target: F0 in T1, followed by the target retained from the preceding trial in T2 and T3. In T4, the retained initially familiar target (N3) was paired with the returning F0, such that neither individual was completely novel (Fig. 5A). Rats preferentially investigated the completely novel targets during T1–T3 but showed no detectable preference between the two familiar targets in T4 (Fig. 5B). These findings are consistent with our control experiments (Fig. S4A, C), in which novelty preference was strongest upon first exposure and was no longer detectable thereafter.

**Figure 5.**
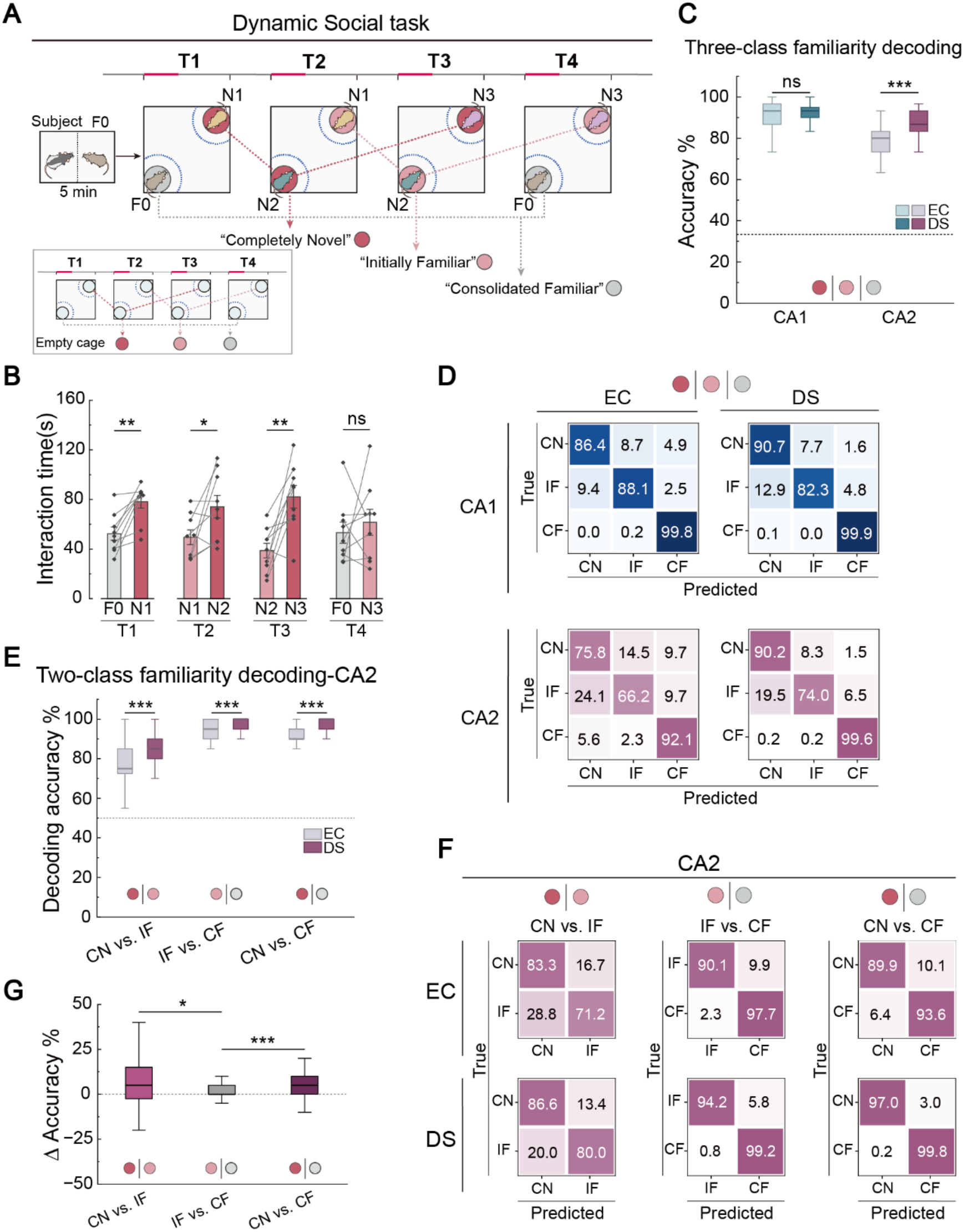
CA2 maintains step-and-tune familiarity coding during dynamic multi-target encounters. **A.** Schematic of the Dynamic Social (DS) paradigm. Three familiarity states were color-coded: completely novel (CN), initially familiar (IF), and consolidated familiar (CF). Across T1–T4, rats encountered changing social targets at two fixed locations. The CF target, F0, was a highly familiar, pre-exposed conspecific. The inset illustrates the corresponding class assignments in the EC task, which preserved the trial-by-location sampling structure of DS. All analyses were restricted to the initial 4-min free-exploration phase of each trial. **B.** Total interaction time with each social target across successive DS trials. Rats interacted longer with the CN target in T1–T3, whereas no preference was detected between the two familiar targets in T4. Paired *t* tests, 9 rats, T1, *t* = 4.215, *P* = 0.003; T2, *t* = 2.345, *P* = 0.047; T3, *t* = 3.865, *P* = 0.005; T4, *t* = 0.621, *P* = 0.552. **C.** Comparison of three-class decoding accuracy for discriminating CN, IF, and CF using CA1 and CA2 neuronal ensembles under EC and DS tasks. Permutation tests, CA1, *P* = 0.211; CA2, *P* < 0.001; subregion × task interaction, *P* < 0.001. Numbers of neurons: CA1, EC, *n* = 214; DS, *n* = 370; CA2, EC, *n* = 145; DS, *n* = 140. **D.** Confusion matrices for three-class decoding in CA1 and CA2, averaged over 100 random-subsampling iterations. Matrices were row-normalized so that each row shows the distribution of predicted classes for a given true class; diagonal values represent correct classifications. **E, F.** Pairwise binary decoding of familiarity states from CA2 population activity in DS, compared with the corresponding EC baselines. (**E**) Decoding accuracy for all state pairs (CN vs. IF; IF vs. CF; CN vs. CF), *n* = 100 iterations. The dashed line indicates chance accuracy (50%). Permutation tests, CN vs. IF: *P* < 0.001; IF vs. CF: *P* < 0.001; CN vs. CF: *P* < 0.001. (**F**) Row-normalized confusion matrices for the corresponding pairwise classifiers. **G.** Pairwise decoding gains, calculated as DS accuracy minus matched EC accuracy (ΔAccuracy), *n* = 100 iterations. Both comparisons involving CN showed greater decoding gains than the IF-CF comparison, with no detectable difference between the two CN-containing comparisons. Permutation tests, ΔCN-IF vs. ΔIF-CF, *P* = 0.012; ΔCN-CF vs. ΔIF-CF, *P* < 0.001; ΔCN-IF vs. ΔCN-CF, *P* = 0.360. Significance markers: *, *P* < 0.05; **, *P* < 0.01; ***, *P* < 0.001; ns, not significant.

As in the other tasks, introducing new social targets did not alter overall population activity in either CA1 or CA2 (Fig. S6A). Neither SC nor RD showed a significant condition-by-trial-pair interaction (Fig. S6B–E), indicating that representational drift across trial pairs was not modulated by the DS task. We therefore focused our analyses on local interaction bouts. As in SR, we grouped DS interaction targets into three familiarity classes according to prior exposure: completely novel (CN), initially familiar (IF), and consolidated familiar (CF), distinguished by color in the experimental schematic (Fig. 5A). Because these classes differed in target identity and sampling across trials and locations, EC bouts were assigned to classes using the same trial-by-location groupings, providing a matched baseline for the task’s spatial and temporal structure. Relative to their respective baselines, however, CA2 showed a significant DS-related decoding gain, whereas CA1 did not, yielding a significant subregion-by-condition interaction (Fig. 5C, D; S6F). The higher EC decoding accuracy in CA1 than in CA2 may partly reflect CA1’s stronger spatial coding. Thus, despite identity turnover and unequal spatiotemporal sampling, CA2 population activity carried information distinguishing social exposure states beyond that captured by the matched EC condition.

Pairwise decoding reproduced the coarse-to-fine organization observed in SR. All three comparisons exceeded their corresponding EC baselines, including IF vs. CF, demonstrating that familiarity-state information remained decodable even without CN targets (Fig. 5E, F; S6G). Moreover, the gains separating CN from IF (ΔCN-IF) and CN from CF (ΔCN-CF) did not differ significantly from each other, but both were significantly greater than the gain separating IF from CF (ΔIF-CF) (Fig. 5G; S6H). Notably, the CN-IF pair constitutes a pure familiarity contrast, as the same animals (N1, N2, and N3) occupied the same unaltered locations in both states, whereas IF and CF involved different individuals (the retained target vs. F0). Thus, despite CF featuring the highly familiar F0, the IF vs. CF gain remained smaller than the CN-IF gain, preserving the step-and-tune ordering observed in SR. Together, these results show that step-and-tune familiarity coding in CA2 generalizes to dynamic multi-target encounters and remains stable as target identities change across trials.

## Discussion

The social world is neither static nor binary: conspecifics move, and strangers become familiar. Here we show that dorsal CA1 and CA2 support these two operations with dissociable population strategies in female rats (Fig. 6). When a social target was relocated, both subregions adjusted firing locally around the target’s new position without detectable task-specific global reorganization, but they did so in opposite directions of emphasis: CA2 amplified activity near the relocated conspecific, whereas CA1 showed a comparatively slight local reduction. In parallel, CA2 population activity distinguished completely novel, initially familiar, and highly familiar encounters, with larger decoding gains for comparisons involving novelty. This “step-and-tune” organization combined categorical novelty detection with finer discrimination among familiar states, persisted after overt investigation had habituated, and generalized to encounters with changing social partners. Because most prior CA2 work used male rodents, these findings extend CA2 social coding to female rats and provide a baseline for future sex-comparative studies.

**Figure 6.**
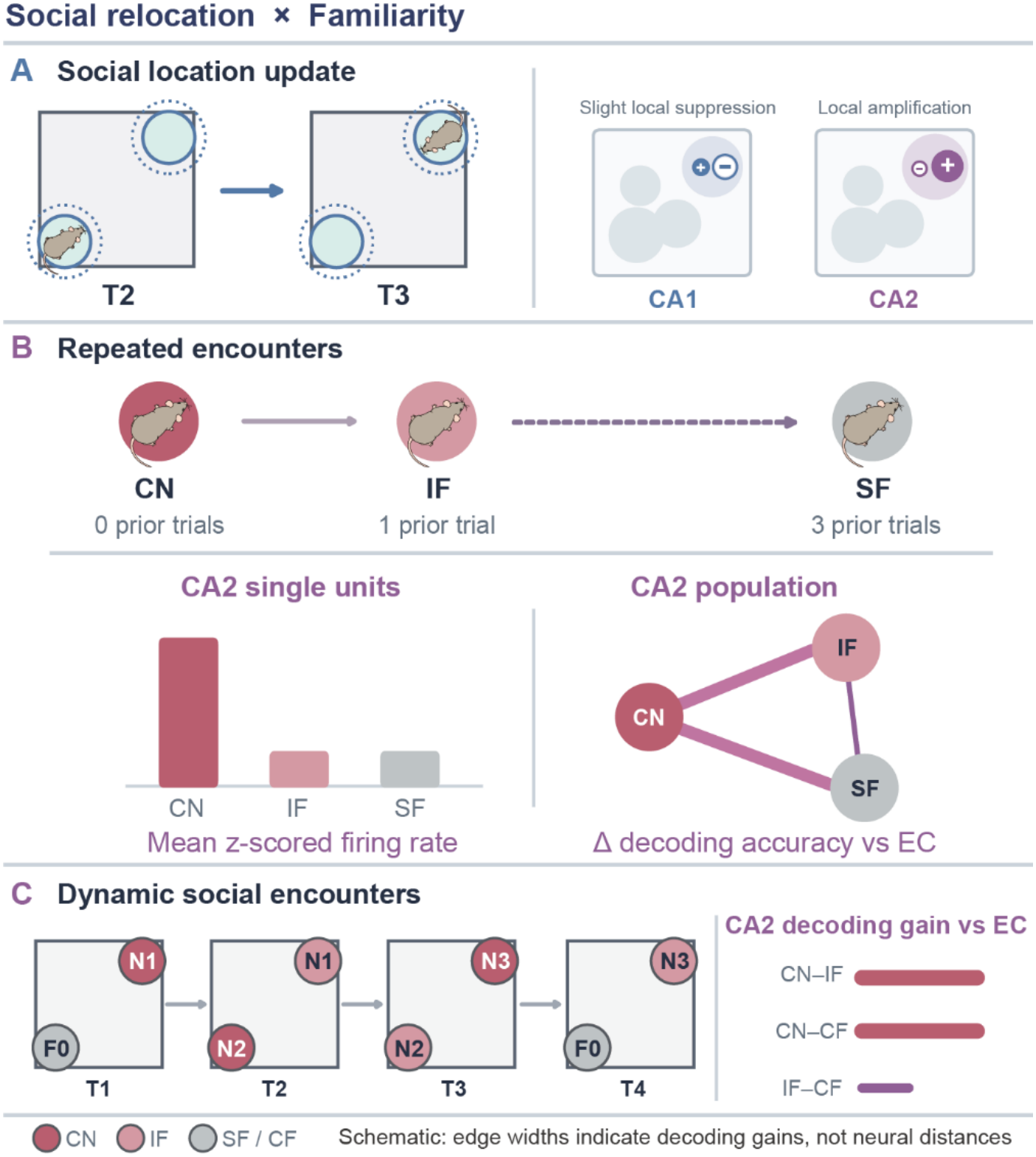
Schematic summary of social location updating and step-and-tune familiarity coding in dorsal CA2. **A.** Social relocation elicits local CA2 amplification and slight CA1 suppression; neither region showed task-specific global reorganization; symbol sizes indicate relative contributions of firing increases (+) and decreases (−). **B.** Repeated encounters. Across successive encounters (CN, 0 prior; IF, 1 prior; SF, 3 priors), CA2 single units exhibited a strong response to the first encounter that declined rapidly with familiarization (left). At the population level, decoding separated the three familiarity states, with larger gains for comparisons involving novelty (CN-IF, CN-SF) than for the IF-SF comparison (right). **C.** Dynamic social encounters. In the DS task, the same organization persisted across changing target identities, with larger CA2 decoding gains for comparisons involving CN (CN-IF, CN-CF) than for IF vs. CF. Colors indicate familiarity states: CN (red), IF (pink), and SF/CF (gray). Schematic edge widths and bar heights indicate decoding gains relative to the matched empty-cage condition, not neural distances or absolute effect sizes.

These results refine our understanding of how the hippocampus updates social representations. Introducing a social stimulus into a previously nonsocial environment can induce profound reorganization in CA2 activity (17), and a subset of CA2 place fields remaps to track conspecifics when two stimulus animals exchange positions (19). Our data suggest that the extent of representational updating scales with the magnitude of change in the broader social context: when the social context is otherwise stable, relocating or replacing a single target is accommodated through local firing-rate adjustments within the existing spatial framework rather than wholesale map reconfiguration. This functional dissociation may reflect CA2-driven feedforward inhibition of CA1: stimulation of CA2 pyramidal cells evokes strong disynaptic inhibition in CA1 pyramidal neurons (36, 37), and silencing CA2 transmission renders the hippocampus hyperexcitable (38). By coupling CA2 amplification to CA1 restraint, this circuit could keep relocation-related updates focal, preserving CA1’s spatial framework while social salience is registered (39, 40).

Our familiarity results connect CA2’s established causal role in social recognition (14, 15, 23) to models of familiarity geometry. Boyle et al. linked novel and familiar social experiences to distinct CA2 population organizations and predicted representational states at intermediate familiarity (24); our initially familiar and session-familiar states provide direct empirical evidence for such intermediate coding. One caveat concerns identity: decoding gains in our task were dominated by familiarity state rather than by target identity, but in mice CA2 populations distinguish conspecific identities (19, 24) and bat hippocampal neurons encode identity, sex, and hierarchy (12). In bats, these representations are themselves strongly dependent on behavioral state and context (41, 42). We speculate that attention may be the common variable: in our task it graded with novelty rather than identity, and in bats coding strength appears to track where attention is directed. Species, task structure, or the restricted familiarity regime sampled here could account for any remaining discrepancy. At the circuit level, familiarity-related CA2 activity could gate the updating of identity-specific social memories in ventral CA1 (16, 43, 44), the CA1 subdomain most strongly targeted by dorsal CA2 axons (45). Supramammillary (SuM) and fasciola cinereum (FC) inputs provide candidate sources of novelty and familiarity signals (35, 46–48), and the suppression of FC-projecting SuM neurons alongside potentiation of FC responses by familiarity (35) mirrors the step-and-tune pattern observed here.

Two features of our design proved essential and deserve emphasis. First, pronounced T1-T2 representational drift persisted despite extensive habituation, consistent with ongoing representational change in familiar environments (5–7, 28); the spatiotemporally matched empty-cage baseline was therefore critical for isolating genuine social effects from background drift. Second, rapid behavioral habituation in prolonged trials compressed the observable dynamic range of social investigation, yet CA2 retained familiarity distinctions across trials, indicating that neural coding of social experience outlasts the behavior used to measure it. The persistence of this code raises the question of how social experience is stabilized. Consistent with such an offline process, CA2 sharp-wave ripples are modulated by social experience and support social memory consolidation (19, 21, 49).

Several limitations qualify these conclusions. We recorded only in female rats; whether the same organization holds in males remains untested. Familiarity states were not fully crossed with identity, location, and time, so we relied on decoding gains relative to the matched EC baseline rather than interpreting absolute decoding accuracy as reflecting familiarity alone, and pseudo-population decoding ignores within-animal coordinated activity. The prolonged 10-min trials that enabled both spatial updating and familiarization yielded coarse sampling of familiarity states, and the predominantly proximal CA1 recordings leave open whether distal CA1, which preferentially encodes object-location updates (33), responds differently to object relocation. Resolving how the step-and-tune code identified here is transmitted to downstream circuits and translated into social memory and behavior will require cell-type-specific recording and causal manipulations in both sexes.

## Data, Materials, and Software Availability

All data supporting the findings of this study, if not available in the Supplementary Data file, are available from the Lead Contact upon request. Custom analysis code is available as Supplementary Code. Standard algorithms and publicly available software tools used in the analyses are referenced in the Methods section.

## Acknowledgments

This research was supported by grants from the Science and Technology Innovation (STI) 2030-Major Projects (2022ZD0205000 to L.L.), CAS “Light of West China” Program (xbzg-zdsys-202404 to L.L.), Yunnan Revitalization Talent Support Program (Yunling Scholar Project to L.L.), and Yunnan Fundamental Research Projects (202401AT070206 to X.C.).

## Author Contributions

J.L.L., X.C., and L.L. conceived and designed the experiments. J.L.L. performed the experiments. S.Y.H., R.Z. and X.C. assisted with the hyperdrive preparation and implantation. J.L.L. analyzed the data and prepared the figures. Y.M.S. performed the clustering and decoding analyses. J.L.L., X.C., and L.L. wrote the manuscript. J.L.L. and Y.M.S. contributed equally to this work.

## Materials and Methods

### Subjects

Ten adult female Long-Evans rats (3–4 months old; 400–500 g) served as experimental subjects, and younger female conspecifics (at least 1 month younger) served as social stimuli. Brain sections from three additional age- and strain-matched female rats were used for immunostaining to delineate the CA1–CA2 border. Animals were housed under controlled laboratory conditions (20–23 °C, 40–60% relative humidity) with a reversed 12-h light/dark cycle (lights off at 9:00 a.m.). Experimental rats were housed individually following surgical implantation. All behavioral testing and electrophysiological recordings were conducted during the dark phase. To promote exploration, experimental rats were maintained under mild food restriction at 85–90% of their free-feeding body weight. Water was available ad libitum throughout the experiment.

All experimental procedures were conducted at the Kunming Institute of Zoology, Chinese Academy of Sciences (Kunming, China), in accordance with national and institutional guidelines for laboratory animal care and use. The study was approved by the Institutional Animal Care and Use Committee of the Kunming Institute of Zoology (Approval No. KIZ-IACUC-RE-2021-06-020). Every effort was made to minimize animal suffering and reduce the number of animals used.

### Electrode preparation

Custom multi-tetrode hyperdrives were prepared as previously described (50), with each drive comprising 18 independently movable tetrodes. Tetrodes were fabricated from 17-µm polyimide-coated platinum–iridium (90:10) wire (California Fine Wire, USA). The tetrode tips were electroplated using a Biomega system (Bio-Signal Technologies, China) to achieve impedances of 150–250 kΩ at 1 kHz. Assembled drives were sterilized with ethylene oxide (Sanqiang Medical, China) no more than 48 h before implantation.

### Surgery

Rats were anesthetized with isoflurane (0.5–3% v/v in oxygen; flow rate, 0.8–1.0 L/min), with the concentration adjusted according to real-time physiological monitoring (RWD Life Science, China). Meloxicam (1 mg/kg), enrofloxacin (5 mg/kg), and atropine (0.1 mg/kg) were administered subcutaneously for perioperative analgesia, antimicrobial prophylaxis, and reduction of airway secretions, respectively. Animals were secured in a stereotaxic frame (RWD Life Science, China), and 2% lidocaine (200 µL) was injected subcutaneously into the scalp. Following craniotomy and removal of the dura, a hyperdrive was implanted to target the right dorsal hippocampal CA1 and CA2 subregions. Targeting coordinates spanned 3.3–4.8 mm posterior to bregma and 3.3–5.1 mm lateral to the midline. Two skull screws positioned above the cerebellum served as the electrical ground, and two reference tetrodes were placed in an electrically silent cortical region for differential recording. The entire assembly was secured to the skull using stainless-steel screws and dental cement. Postoperatively, rats received a soft diet and daily injections of meloxicam and enrofloxacin for 5–7 days, until fully recovered.

### Electrophysiological recordings

On the day of implantation, tetrodes were lowered into the superficial cortex. Over the subsequent days, they were advanced in small daily increments until reaching the pyramidal cell layers of dorsal CA1 and CA2. The target layers were identified by high-amplitude complex-spike activity, and the emergence of characteristic theta oscillations during locomotion (51). To ensure recording stability, tetrodes remained stationary for at least 24 h before experimental recording sessions. Electrophysiological data were acquired as previously described (33). Each tetrode was advanced sequentially to sample multiple depths, with a minimum vertical separation of 40 μm between adjacent recording sites to minimize overlap between sampled neuronal populations.

Neural signals were amplified, band-pass filtered (300 Hz–7.5 kHz), and digitized at 30 kHz using a Zeus multichannel data-acquisition system (Bio-Signal Technologies, China). Spike waveforms that crossed a −50-µV threshold were time-stamped and recorded in 1-ms windows, with a tetrode positioned in an electrically quiet cortical region serving as the reference. The animal’s position was tracked continuously at 50 Hz using head-mounted LEDs and a Cyclops video-tracking system (Bio-Signal Technologies, China).

### Test environments and trial structure

Behavioral experiments were conducted in a dimly lit square open-field arena (100 × 100 cm; illumination, <10 lux). Two wire cages (radius, 9 cm), designated Cage 1 (top-right) and Cage 2 (bottom-left), remained in fixed positions in opposite corners throughout the experiments. Before experimental recording, rats were habituated to the arena containing the empty metal cages for at least 1 week to minimize neophobia and promote natural exploratory and interactive behaviors.

Each experimental paradigm consisted of four consecutive 10-min trials separated by 5-min intertrial intervals (ITIs). To combine an initial period of undisturbed stimulus-driven exploration with the extensive spatial coverage required for reliable place-cell mapping, each trial comprised an initial 4-min free-exploration phase followed by a 6-min foraging phase, during which cookie crumbs were scattered randomly across the arena to encourage complete trajectory coverage. During the ITIs, rats were transferred to a flowerpot to which they had previously been habituated, while the arena and metal cages were wiped with 75% ethanol and dried to minimize residual olfactory cues.

### Behavioral paradigms

All rats except R1437 completed a 4-day experimental cycle, with one paradigm conducted per day:

1. **Empty cage (EC) task**: Both Cage 1 and Cage 2 remained empty throughout all four trials.
2. **Object relocation (OR) task**: A toy rat was placed in Cage 2 during T1 and T2, relocated to Cage 1 in T3, and returned to Cage 2 in T4.
3. **Social relocation (SR) task**: The procedure was identical to the OR task, except that the toy rat was replaced by an initially unfamiliar female conspecific (S1). The same stimulus animal was used throughout all four trials.
4. **Dynamic social (DS) task**: After an overnight interval allowing sleep-associated consolidation, the experimental rat was re-exposed to the previous day’s SR target (S1) for 5 min before DS testing. S1 was designated the consolidated familiar (CF) target F0. The trial sequence was as follows:

T1: F0 was placed in Cage 2, and a completely novel female conspecific (N1) was placed in Cage 1.

T2: F0 was replaced by a second novel conspecific (N2), while N1 remained in Cage 1. T3: N1 was replaced by a third novel conspecific (N3), while N2 remained in Cage 2.

T4: N2 was replaced by the returning F0, while N3 remained in Cage 1.

R1437 died unexpectedly during the recording period and therefore contributed data only to the SR and DS tasks.

### Additional behavioral assays

To exclude potential behavioral effects of electrode tethering and to determine whether the attenuated preference observed in T4 of the DS task could reflect social fatigue caused by successive encounters with multiple targets, an independent, untethered cohort underwent two supplementary assays. Both assays were conducted in a 72 × 72 cm open-field arena using 5-min trials separated by 5-min ITIs. The arena and cages were cleaned thoroughly with 75% ethanol between trials.

1. **Social habituation task** (Day 1): T1 served as an empty-cage baseline. During T2–T5, the same conspecific (S0) was presented repeatedly in one cage to characterize the time course of social-exploration habituation.
2. **Social novelty preference task** (Day 2): T1 again served as an empty-cage baseline. In T2, S0 was reintroduced to reinforce familiarity and was subsequently designated “Familiar.” During T3–T5, the same initially novel conspecific was presented in the opposite cage alongside the familiar rat. This design allowed us to track the decline in novelty preference across repeated exposures without introducing multiple identity switches.

### Behavioral analysis

Social interaction was defined as the experimental rat’s head entering within 6 cm of the perimeter of either wire cage. The interaction zones surrounding Cage 1 and Cage 2 were designated Zone 1 and Zone 2, respectively. This stringent spatial criterion, adapted from previous studies (23, 24, 39), minimized incidental pass-bys and helped ensure that the extracted neural activity corresponded to deliberate target investigation. The same criterion was applied uniformly to behavioral scoring and neural-data extraction.

To avoid potential confounds associated with the subsequent foraging phase, behavioral analyses were restricted to the initial 4-min free-exploration period of each trial. All epochs during which the rat’s head was within an interaction zone were extracted and concatenated to calculate the following metrics:

#### Interaction time

The cumulative time spent in Zone 1 or Zone 2 during the first 4 min, used as an index of target investigation and social recognition.

#### Average locomotion speed

The mean instantaneous velocity within the predefined interaction zones across the concatenated epochs, used to assess locomotor behavior during target investigation.

### Histology and recording site verification

Following the final recording session, rats were deeply anesthetized with the electrodes left in place and transcardially perfused with 0.9% saline followed by formalin. Brains were postfixed, cryoprotected in graded 20–30% sucrose solutions, and sectioned coronally at 40 µm using a microtome (KD-2950, KEDEE, China). Sections were Nissl-stained with cresyl violet (Sigma-Aldrich, Cat# C5042-10G) and imaged using a bright-field microscope (UB103i, COIC, China) equipped with 2×/0.06 NA and 4×/0.13 NA objectives. Images were acquired using UOPView v2.0 software, and tetrode tracks were reconstructed across adjacent sections.

CA1 and CA2 boundaries were initially estimated according to published anatomical criteria and cytoarchitectonic features (7). To verify subregional assignments, sections from three age- and strain-matched female rats underwent the same histological processing for Purkinje cell protein 4 (PCP4) immunofluorescence. Briefly, sections were blocked for 1 h in PBS containing 3% normal goat serum and 0.5% Triton X-100 and then incubated overnight at 4 °C with rabbit anti-PCP4 antibody (1:1,000; Sigma-Aldrich, Cat# HPA005792, RRID: AB_1855086). After washing in PBS, sections were incubated for 2 h at room temperature in the dark with CoraLite 488-conjugated goat anti-rabbit IgG (1:500; Proteintech, Cat# SA00013-2, RRID: AB_2797132). Sections were mounted on gelatin-coated slides, coverslipped with DAPI-containing antifade mounting medium (Beyotime, Cat# P0131), and imaged using a TissueFAXS PLUS confocal cytometer (TissueGnostics, Austria) equipped with a 10×/0.3 NA objective. These PCP4-labeled sections served as anatomical reference templates for CA1 and CA2 assignments. Following the established rationale in previous in vivo CA2 studies (23), any residual misclassification near the CA1/CA2 border would be expected to dilute, rather than artificially inflate, the observed functional differences, making the subregional comparisons conservative.

### Spike sorting and cell classification

As previously described (33), offline single-unit sorting was performed on continuous full-session recordings using MClust v4.4 (MATLAB) before the data were segmented into four trial epochs. Clusters were manually delineated in two-dimensional projections of peak amplitude, waveform energy, and peak-to-valley differences across tetrode channels and were evaluated using waveform morphology and autocorrelograms. Putative pyramidal neurons were defined by peak-to-valley widths >200 μs, mean firing rates <5 Hz, and complex-spike bursting. Interneurons, axonal fibers, and repeated units (identified by highly overlapping spatial maps or similar inter-spike interval distributions) were excluded.

### Rate maps and place fields

To exclude resting periods and tracking artifacts, epochs with movement speeds <2.5 cm/s or >100 cm/s were removed. Only cells with a mean firing rate ≥0.10 Hz, calculated as the total spike count divided by trial duration, were included in the analysis. Raw spatial firing-rate maps were generated in 5 × 5 cm bins by dividing the spike count in each bin by the corresponding dwell time and were subsequently smoothed using a Gaussian filter. A valid place field was defined as a contiguous region of at least nine bins (≥225 cm²) in which the local firing rate exceeded 20% of the cell’s peak firing rate, with an in-field peak firing rate ≥1 Hz. For each cell, the total number of distinct, nonoverlapping place fields was quantified.

### Spatial modulation metrics

The following metrics were calculated to quantify spatial tuning (52):

#### Spatial Information

Spatial information content (*SI_c_*, bits/spike) was calculated as:

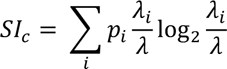

where *p_i_* is the occupancy probability of the *i*-th bin, calculated as the dwell time in that bin divided by the total trial time; *λ_i_* is the mean firing rate in the bin, and *λ* is the cell’s overall mean firing rate.

#### Spatial Coherence

Spatial coherence was calculated as the Pearson correlation between the firing rate in each unsmoothed spatial bin and the mean firing rate of its eight adjacent bins.

#### Spatial Stability

Within-trial spatial stability was calculated as the Pearson correlation between smoothed rate maps generated from the first and second halves of each trial.

### Population vector correlation (PVC)

For each condition, rate maps from all principal neurons were stacked into a three-dimensional array (20 × 20 spatial bins × N cells), including neurons with mean firing rates <0.10 Hz or without defined place fields. The firing rates across cells in each spatial bin constituted the local population vector (PV). For each trial pair, Pearson correlations were calculated between PVs at corresponding spatial locations.

### Spatial correlation (SC)

To assess the stability of spatial firing patterns across trials, we calculated the Pearson correlation between paired smoothed rate maps (5 × 5 cm bins). Map pairs were excluded if the cell’s mean firing rate was <0.10 Hz in both trials.

### Rate difference (RD) and rate modulation index (RMI)

To assess firing-rate changes across the entire arena, we calculated the normalized absolute rate difference (RD) between paired trials:

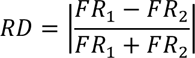

where *FR_1_* and *FR_2_* are the mean firing rates of the same cell across the entire arena in the first and second trials, respectively. An RD of 1 indicates firing exclusively in one trial, whereas an RD of 0 indicates equal firing rates across trials.

To quantify target-related local rate modulation, we calculated the signed rate modulation index (RMI) within a region of interest (ROI), defined as the area within 6 cm of the wire-cage perimeter:

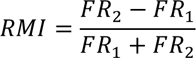

where *FR_1_* and *FR_2_* are the mean firing rates within the ROI in the first and second trials, respectively.

Positive RMI values indicate increased local firing in the second trial, whereas negative values indicate decreased local firing. RMI was defined as zero when local firing rates were equal across trials, including when both were zero.

### K-means clustering

To identify recurring patterns of local rate modulation, each active pyramidal neuron was represented by a two-dimensional feature vector containing its signed RMI values in Zone 1 and Zone 2 across the T2-T3 relocation transition. Neurons recorded in CA1 and CA2 in the EC, OR, and SR paradigms were pooled to obtain a common clustering solution. K-means clustering was performed in the two-dimensional RMI space. Candidate solutions with k = 2–15 were evaluated using the mean silhouette coefficient; an eight-cluster solution was retained for the final analysis.

Clusters were labeled post hoc according to the positions of their centroids in RMI space. The eight clusters corresponded to distinct joint modulation patterns: predominant positive or negative modulation in Zone 1 or Zone 2 alone (Z1+, Z2^ST^; Z1−, Z2^ST^; Z1^ST^, Z2+; Z1^ST^, Z2−), combined positive or negative modulation in both zones (Z1^+^, Z2^+^; Z1^+^, Z2^−^; Z1^−^, Z2^−^), or comparatively little modulation in either zone (stable, ST). Because RMI saturates at ±1 when a cell fires in only one of the two trials within a zone, centroids at the boundaries of the RMI space reflect saturated single-trial modulation. The proportion of each subpopulation was then calculated separately for each hippocampal subregion and behavioral paradigm.

### Population decoding and firing-rate normalization

Population decoding was performed using random forest classifiers applied to bout-level firing rates during active interaction (scikit-learn 1.3.2 (53)). Firing rates were z-scored within each trial (using the mean and standard deviation across all interaction bouts in Zone 1, Zone 2, and the nonsocial zones) to reduce intertrial baseline differences; the same normalization was used for the single-cell analyses in Fig. 4D, E. For each bout, the mean z-scored rate of each neuron constituted one feature, yielding a bout-by-neuron matrix for each animal, hippocampal region, and paradigm.

For the single-target tasks, bouts were restricted to Zone 2 during T1, T2, and T4 (T3 excluded because the target was relocated) and labeled completely novel (CN; T1), initially familiar (IF; T2), or session familiar (SF; T4); the same trial-based labeling was applied to the OR and EC controls. For the DS task, bouts were grouped by target experience history: CN comprised the newly introduced targets (T1-Zone 1, T2-Zone 2, T3-Zone 1), IF comprised targets encountered once previously (T2-Zone 1, T3-Zone 2, T4-Zone 1), and consolidated familiar (CF) comprised the pre-exposed target (T1-Zone 2) and its reappearance (T4-Zone 2). EC bouts were grouped using the same trial-zone assignments.

Only bouts lasting ≥1 s during the initial 4-min exploration phase were included, and sessions with fewer than five valid bouts per class were excluded. Within each animal, equal bout numbers were sampled without replacement from every class, concatenated across animals into pseudo-populations, and downsampled to a common neuron number within each comparison. Classifier hyperparameters (default) were fixed across all analyses.

Three-class classifiers discriminated CN, IF, and SF (single-target tasks) or CN, IF, and CF (DS); separate binary classifiers were trained for each state pair. Performance was quantified as classification accuracy using leave-one-pseudo-trial-out cross-validation, and the complete sampling and cross-validation procedure was repeated 100 times. Decoding gain was defined as accuracy relative to the spatiotemporally matched EC baseline. Significance was assessed using neuron-assignment permutation tests (1,000 permutations): within each resampling iteration, neuronal features from the compared groups were pooled and group assignments randomly permuted while preserving population sizes, and the resulting null distributions were used to evaluate decoding gains, differences among binary decoding gains, and region-by-paradigm interactions.

### Statistical analysis

All statistical analyses were performed using custom MATLAB scripts (RRID: SCR_001622), Python 3.10 (Python Software Foundation, RRID:SCR_008394) and GraphPad Prism 9.5.0 (GraphPad Software, USA; RRID: SCR_002798). Data normality was assessed using Shapiro-Wilk tests. Data are presented as means ± standard error of the mean (SEM) or as medians with interquartile ranges (IQRs), as appropriate. In box plots, center lines represent medians, and box limits indicate the 25th and 75th percentiles. All statistical tests were two-tailed, with a significance threshold of α = 0.05 (\**P* < 0.05, \*\**P* < 0.01, \*\*\**P* < 0.001; ns, not significant). Subregional comparisons of spatial tuning properties between CA1 and CA2 were performed using Mann-Whitney U tests. Differences between the cumulative distributions of absolute firing-rate increases and decreases were assessed using a two-sample Kolmogorov-Smirnov test. Within-cell or within-animal paired comparisons across trials were assessed using Wilcoxon signed-rank tests or paired *t*-tests, as appropriate. Multi-group and multifactorial data were analyzed using one- or two-way ANOVA, with repeated-measures or mixed-design variants as appropriate, followed by Holm–Bonferroni-corrected *post hoc* comparisons. Nonparametric multi-group data were analyzed using Kruskal-Wallis or Friedman tests, as appropriate, followed by *post hoc* pairwise comparisons. Proportional distributions of functional subpopulations were compared using Pearson’s chi-squared tests. Decoding significance was assessed using the permutation tests described above.

## Notes

### Competing Interest Statement

The authors have declared no competing interest.

### Summary of Updates

Discussion section updated to expand on the role of behavioral state, context, and attention in hippocampal social identity coding, with two additional references cited.

## References

1. L. L. Colgin, E. I. Moser, M. B. Moser, Understanding memory through hippocampal remapping. Trends Neurosci 31, 469–477 (2008).

2. P. Latuske, O. Kornienko, L. Kohler, K. Allen, Hippocampal Remapping and Its Entorhinal Origin. Front Behav Neurosci 11, 253 (2017).

3. E. I. Moser, M. B. Moser, B. L. McNaughton, Spatial representation in the hippocampal formation: a history. Nat Neurosci 20, 1448–1464 (2017).

4. M. E. Wintzer, R. Boehringer, D. Polygalov, T. J. McHugh, The hippocampal CA2 ensemble is sensitive to contextual change. J Neurosci 34, 3056–3066 (2014).

5. E. A. Mankin, G. W. Diehl, F. T. Sparks, S. Leutgeb, J. K. Leutgeb, Hippocampal CA2 activity patterns change over time to a larger extent than between spatial contexts. Neuron 85, 190–201 (2015).

6. H. Lee, C. Wang, S. S. Deshmukh, J. J. Knierim, Neural population evidence of functional heterogeneity along the CA3 transverse axis: pattern completion versus pattern separation. Neuron 87, 1093–1105 (2015).

7. L. Lu, K. M. Igarashi, M. P. Witter, E. I. Moser, M. B. Moser, Topography of place maps along the CA3-to-CA2 axis of the hippocampus. Neuron 87, 1078–1092 (2015).

8. C. J. MacDonald, S. Tonegawa, Crucial role for CA2 inputs in the sequential organization of CA1 time cells supporting memory. Proceedings of the National Academy of Sciences 118 (2021).

9. T. Danjo, T. Toyoizumi, S. Fujisawa, Spatial representations of self and other in the hippocampus. Science 359, 213–218 (2018).

10. D. B. Omer, S. R. Maimon, L. Las, N. Ulanovsky, Social place-cells in the bat hippocampus. Science 359, 218–224 (2018).

11. X. Mou, A. Pokhrel, P. Suresh, D. Ji, Observational learning promotes hippocampal remote awake replay toward future reward locations. Neuron 110, 891–902.e897 (2022).

12. S. Ray et al., Hippocampal coding of identity, sex, hierarchy, and affiliation in a social group of wild fruit bats. Science 387, eadk9385 (2025).

13. X. Zhang et al., Multiplexed representation of others in the hippocampal CA1 subfield of female mice. Nature Communications 15 (2024).

14. F. L. Hitti, S. A. Siegelbaum, The hippocampal CA2 region is essential for social memory. Nature 508, 88–92 (2014).

15. E. L. Stevenson, H. K. Caldwell, Lesions to the CA2 region of the hippocampus impair social memory in mice. Eur J Neurosci 40, 3294–3301 (2014).

16. T. Meira et al., A hippocampal circuit linking dorsal CA2 to ventral CA1 critical for social memory dynamics. Nat Commun 9, 4163 (2018).

17. G. M. Alexander et al., Social and novel contexts modify hippocampal CA2 representations of space. Nat Commun 7, 10300 (2016).

18. E. Robson et al., Social odors drive hippocampal CA2 place cell responses to social stimuli. Progress in Neurobiology 245 (2025).

19. A. Oliva, A. Fernández-Ruiz, F. Leroy, S. A. Siegelbaum, Hippocampal CA2 sharp-wave ripples reactivate and promote social memory. Nature 587, 264–269 (2020).

20. H. Qin et al., REM sleep-active hypothalamic neurons may contribute to hippocampal social-memory consolidation. Neuron 110, 4000–4014.e4006 (2022).

21. A. Chung et al., Neotenic expansion of adult-born dentate granule cells reconfigures GABAergic inhibition to enhance social memory consolidation. Nat Neurosci 10.1038/s41593-026-02503-w (2026).

22. B. J. Laham, I. R. Gore, C. J. Brown, E. Gould, Adult-born granule cells modulate CA2 network activity during retrieval of developmental memories of the mother. Elife 12 (2024).

23. M. L. Donegan et al., Coding of social novelty in the hippocampal CA2 region and its disruption and rescue in a 22q11.2 microdeletion mouse model. Nature Neuroscience 23, 1365–1375 (2020).

24. L. M. Boyle, L. Posani, S. Irfan, S. A. Siegelbaum, S. Fusi, Tuned geometries of hippocampal representations meet the computational demands of social memory. Neuron 112, 1358–1371.e1359 (2024).

25. A. Watarai, K. Tao, T. Okuyama, Representation of sex-specific social memory in ventral CA1 neurons. Science 389 (2025).

26. N. L. Cappaert, N. M. van Strien, M. P. Witter, “Hippocampal Formation” in The Rat Nervous System, G. Paxinos, Ed. (Academic Press, 2015), 10.1016/B978-0-12-374245-2.00020-6 chap. 20, pp. 511–573.

27. A. San Antonio, K. Liban, T. Ikrar, E. Tsyganovskiy, X. Xu, Distinct physiological and developmental properties of hippocampal CA2 subfield revealed by using anti-Purkinje cell protein 4 (PCP4) immunostaining. J Comp Neurol 522, 1333–1354 (2014).

28. E. A. Mankin et al., Neuronal code for extended time in the hippocampus. P Natl Acad Sci USA 109, 19462–19467 (2012).

29. Y. Ziv et al., Long-term dynamics of CA1 hippocampal place codes. Nat Neurosci 16, 264–266 (2013).

30. D. Khatib et al., Active experience, not time, determines within-day representational drift in dorsal CA1. Neuron 111, 2348–2356.e2345 (2023).

31. S. Chen, N. Cheng, X. Chen, C. Wang, Integration and competition between space and time in the hippocampus. Neuron 112, 3651–3664.e3658 (2024).

32. C. Chen et al., Single-Field Evolution Rule Governs the Dynamics of Representational Drift in Mouse Hippocampal Dorsal CA1 Region. Adv Sci (Weinh) 13, e09532 (2026).

33. Y. L. Duan et al., Object-translocation induces event coding in the rat hippocampus. Commun Biol 8, 797 (2025).

34. J. N. Ferguson et al., Social amnesia in mice lacking the oxytocin gene. Nature Genetics 25, 284–288 (2000).

35. H. Qin et al., A hypothalamic–hippocampal circuit-driven plasticity in fasciola cinereum mediates social memory. Vita 10.15302/vita.2026.08.0071 (2026).

36. M. Valero et al., Determinants of different deep and superficial CA1 pyramidal cell dynamics during sharp-wave ripples. Nat Neurosci 18, 1281–1290 (2015).

37. V. Robert et al., Local circuit allowing hypothalamic control of hippocampal area CA2 activity and consequences for CA1. eLife 10 (2021).

38. R. Boehringer et al., Chronic Loss of CA2 Transmission Leads to Hippocampal Hyperexcitability. Neuron 94, 642–655.e649 (2017).

39. N. Zhu et al., Hippocampal oscillatory dynamics in freely behaving rats during exploration of social and non-social stimuli. Cognitive Neurodynamics 17, 411–429 (2022).

40. M. Z. Bin Ibrahim et al., Hippocampal CA2 to CA1: A metaplastic switch for memory encoding. Proceedings of the National Academy of Sciences 122 (2025).

41. A. Forli, M. M. Yartsev, Hippocampal representation during collective spatial behaviour in bats. Nature 621, 796–803 (2023).

42. M. C. Snyder, K. K. Qi, M. M. Yartsev, Neural representation of human experimenters in the bat hippocampus. Nat Neurosci 27, 1675–1679 (2024).

43. T. Okuyama, T. Kitamura, D. S. Roy, S. Itohara, S. Tonegawa, Ventral CA1 neurons store social memory. Science 353, 1536–1541 (2016).

44. A. Watarai, K. Tao, M.-Y. Wang, T. Okuyama, Distinct functions of ventral CA1 and dorsal CA2 in social memory. Current Opinion in Neurobiology 68, 29–35 (2021).

45. N. Li et al., The Dorsal CA2 to Ventral CA1 Circuit Contributes to Spatial and Context-Dependent Memories. Neuroscience bulletin 42, 1235–1247 (2026).

46. S. Chen et al., A hypothalamic novelty signal modulates hippocampal memory. Nature 586, 270–274 (2020).

47. E. J. Diethorn, E. Gould, Postnatal development of hippocampal CA2 structure and function during the emergence of social recognition of peers. Hippocampus 33, 208–222 (2022).

48. S. Zhang et al., The supramammillary nucleus as a multifunctional integrative hub: Cell-type diversity, co-transmission, and systems-level control of behavior. Neuroscience & Biobehavioral Reviews 183 (2026).

49. G. M. Alexander et al., CA2 neuronal activity controls hippocampal low gamma and ripple oscillations. Elife 7 (2018).

50. L. Lu, B. Popeney, J. D. Dickman, D. E. Angelaki, Construction of an Improved Multi-Tetrode Hyperdrive for Large-Scale Neural Recording in Behaving Rats. J Vis Exp 10.3791/57388 (2018).

51. L. Lu et al., Impaired hippocampal rate coding after lesions of the lateral entorhinal cortex. Nat Neurosci 16, 1085–1093 (2013).

52. W. E. Skaggs, B. L. McNaughton, M. A. Wilson, C. A. Barnes, Theta phase precession in hippocampal neuronal populations and the compression of temporal sequences. Hippocampus 6, 149–172 (1996).

53. F. Pedregosa et al., Scikit-learn: Machine Learning in Python. J. Mach. Learn. Res. 12, 2825–2830 (2011).

