## Supplementary Figures S1-S6 for "Social location updating and step-and-tune familiarity coding in dorsal hippocampal CA2"

* Xing Cai & Li Lu.

**Email:** caixing@mail.kiz.ac.cn; luli@mail.kiz.ac.cn


### This PDF file includes:


Supplementary Fig. 1 Histological verification of CA1 and CA2 recording locations.

Supplementary Fig. 2 Cumulative temporal drift in the Empty Cage task.

Supplementary Fig. 3 CA1-CA2 representational changes during target relocation.

Supplementary Fig. 4 Social habituation and novelty preference in an independent cohort of unimplanted rats.

Supplementary Fig. 5 Permutation null distributions for familiarity decoding in the SR task.

Supplementary Fig. 6 Global representations and permutation analyses of familiarity decoding in the dynamic social task.

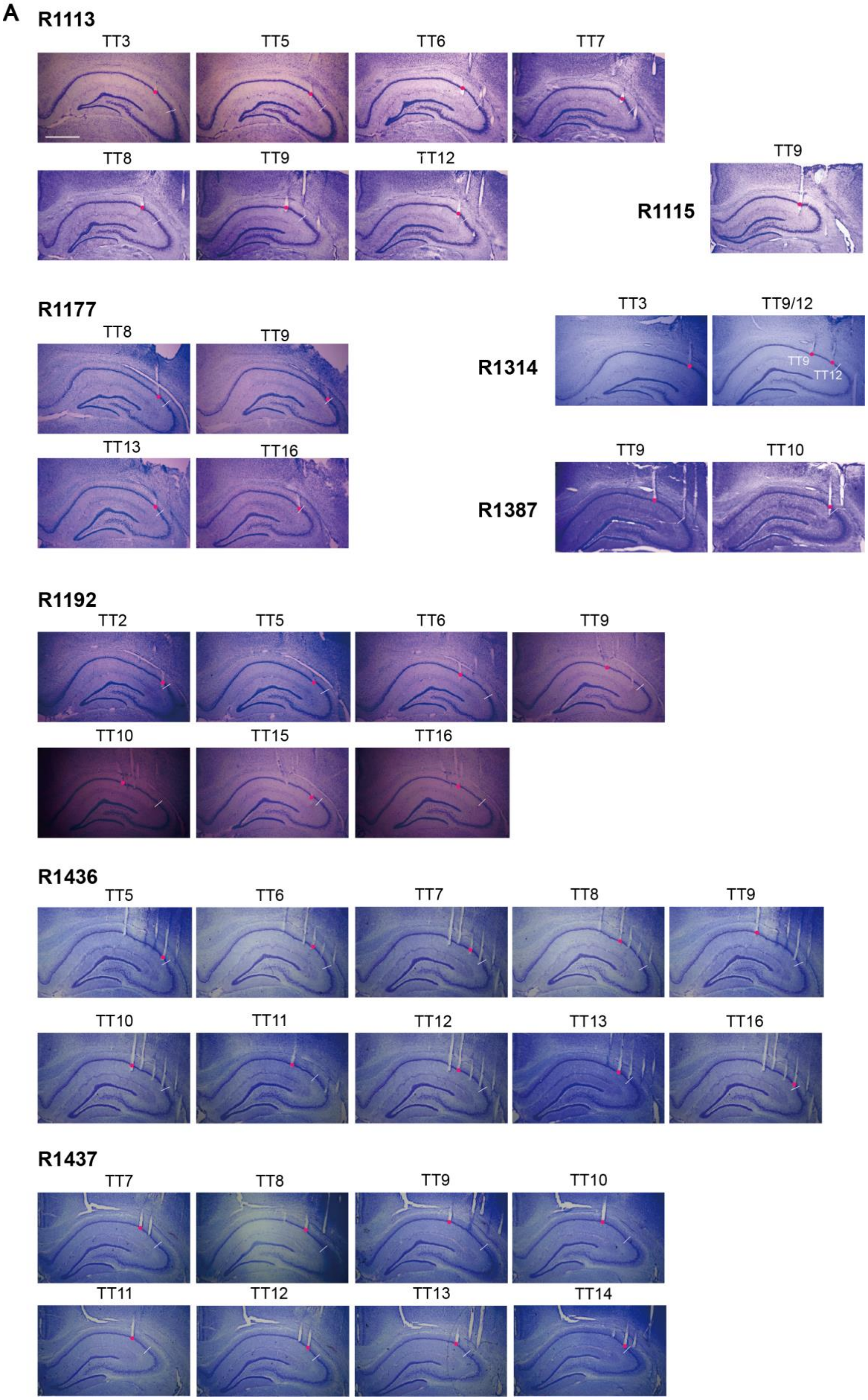

A
R1113
TT3
TT5
TT6
TT7
TT8
TT9
TT12
R1115
TT9
R1177
TT8
TT9
TT13
TT16
R1314
TT3
TT9/12
TT9
TT12
R1387
TT9
TT10
R1192
TT2
TT5
TT6
TT9
TT10
TT15
TT16
R1436
TT5
TT6
TT7
TT8
TT9
TT10
TT11
TT12
TT13
TT16
R1437
TT7
TT8
TT9
TT10
TT11
TT12
TT13
TT14

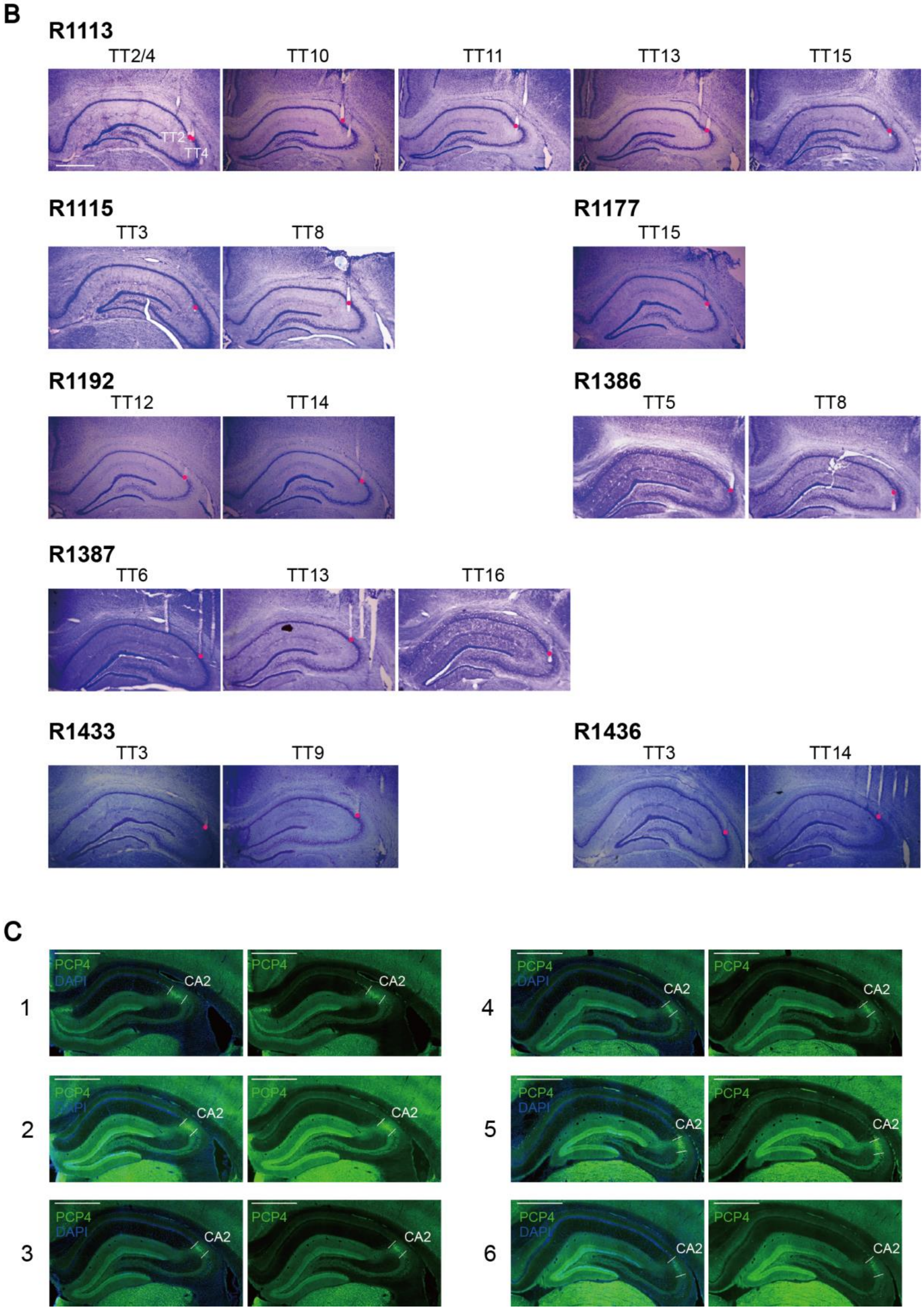


**Supplementary Fig. 1. Histological verification of CA1 and CA2 recording locations.**

**A, B.** Nissl-stained coronal sections showing tetrode tracks and estimated recording locations in dorsal CA1 (**A**) and dorsal CA2 (**B**) across all experimental rats. Images are labeled with the rat

ID (e.g., R1113) and tetrode identifier (e.g., TT3). Red dots indicate estimated recording sites. Scale bars, 1 mm.

**C.** Representative coronal sections (1–6) from three separate rats showing PCP4 immunofluorescence (green) and DAPI counterstaining (blue). PCP4 labeling provides an anatomical reference for delineating the CA2 subregion, which is labeled in each section. Scale bars, 1 mm. DAPI, 4′,6-diamidino-2-phenylindole; PCP4, Purkinje cell protein 4; TT, tetrode.

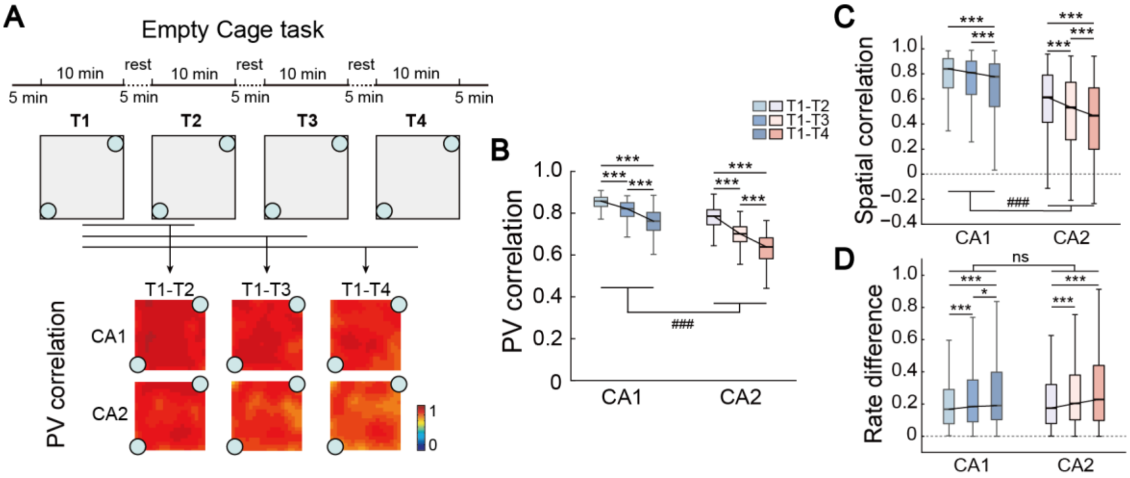


**Supplementary Fig. 2. Cumulative temporal drift in the Empty Cage task.**

**A.** Top: Schematic of the empty-cage (EC) task and the T1-referenced trial comparisons. Bottom: Heatmaps of population vector correlation (PVC) for dorsal CA1 and CA2 ensembles between T1 and each subsequent trial (T1-T2, T1-T3, and T1-T4). The color scale indicates correlation strength. Numbers of neurons: CA1, $n = 378$; CA2, $n = 327$.

**B.** PVC relative to T1 for CA1 and CA2 ensembles across increasing trial intervals. PVC decreased progressively in both subregions, with lower correlations in CA2, indicating stronger population-level temporal drift. Two-way repeated-measures ANOVA, subregion, $F (1, 798) = 490.551$, $P < 0.001$; time, $F (2, 1596) = 2207.883$, $P < 0.001$; subregion × time interaction, $F (2, 1596) = 96.803$, $P < 0.001$.

**C, D.** Spatial correlation (SC; C) and normalized rate difference (RD; D) for CA1 and CA2 active pyramidal cells across the same T1-referenced trial intervals. Two-way mixed-design ANOVA, SC: subregion, $F (1, 518) = 120.443$, $P < 0.001$; time, $F (2, 1036) = 87.615$, $P < 0.001$; subregion × time, $F (2, 1036) = 9.136$, $P < 0.001$. RD: subregion, $F (1, 562) = 0.645$, $P = 0.419$; time, $F (2, 1124) = 36.130$, $P < 0.001$; subregion × time, $F (2, 1124) = 0.231$, $P = 0.794$. Numbers of neurons: CA1, $n = 301$; CA2, $n = 263$.

Significance markers: within-group: *, $P < 0.05$; **, $P < 0.01$; ***, $P < 0.001$; between-group: ###, $P < 0.001$; ns, not significant.

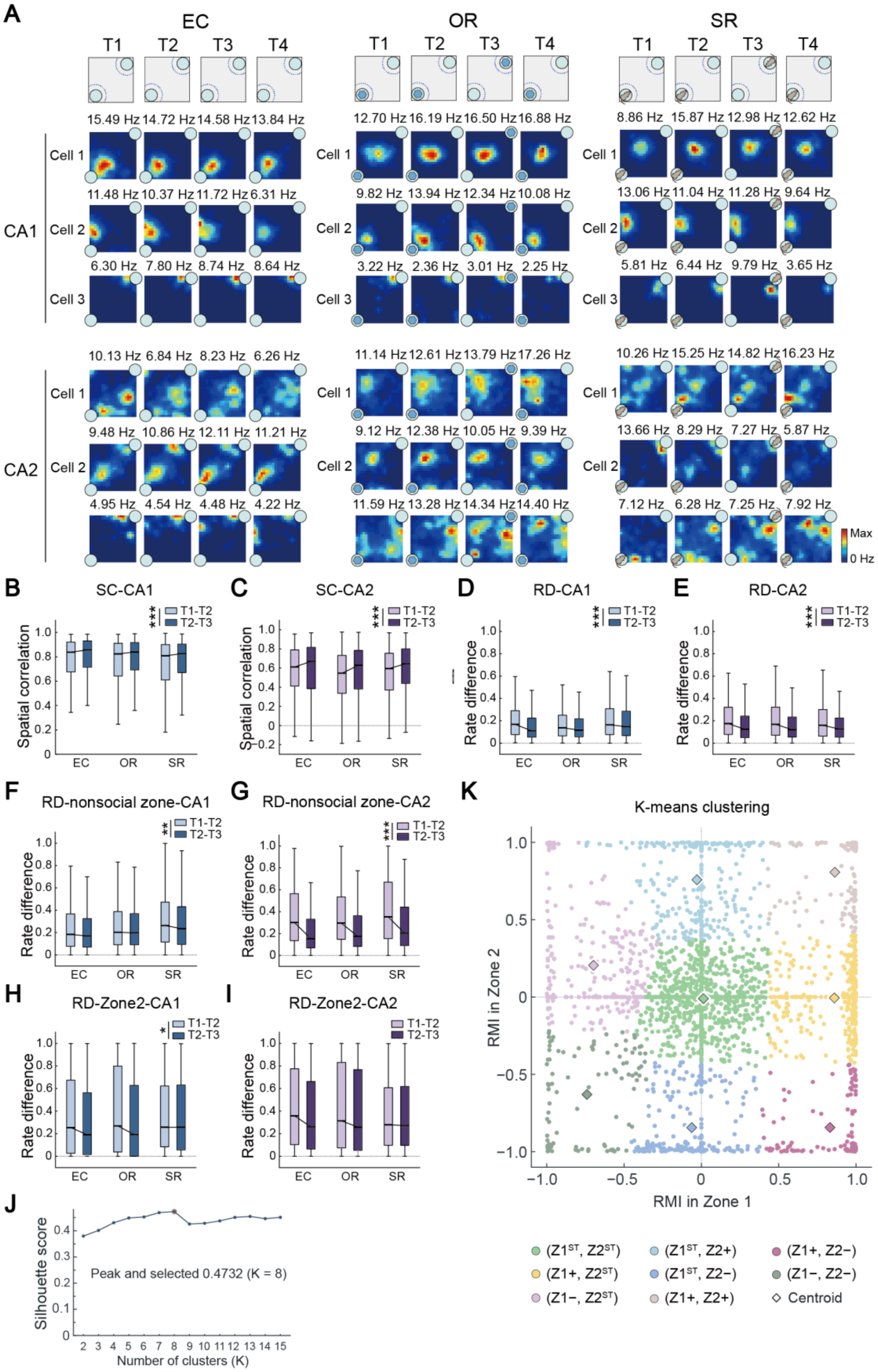

A
EC
T1 T2 T3 T4
OR
T1 T2 T3 T4
SR
T1 T2 T3 T4
CA1
EC
Cell 1: 15.49 Hz 14.72 Hz 14.58 Hz 13.84 Hz
Cell 2: 11.48 Hz 10.37 Hz 11.72 Hz 6.31 Hz
Cell 3: 6.30 Hz 7.80 Hz 8.74 Hz 8.64 Hz
OR
Cell 1: 12.70 Hz 16.19 Hz 16.50 Hz 16.88 Hz
Cell 2: 9.82 Hz 13.94 Hz 12.34 Hz 10.08 Hz
Cell 3: 3.22 Hz 2.36 Hz 3.01 Hz 2.25 Hz
SR
Cell 1: 8.86 Hz 15.87 Hz 12.98 Hz 12.62 Hz
Cell 2: 13.06 Hz 11.04 Hz 11.28 Hz 9.64 Hz
Cell 3: 5.81 Hz 6.44 Hz 9.79 Hz 3.65 Hz
CA2
EC
Cell 1: 10.13 Hz 6.84 Hz 8.23 Hz 6.26 Hz
Cell 2: 9.48 Hz 10.86 Hz 12.11 Hz 11.21 Hz
4.95 Hz 4.54 Hz 4.48 Hz 4.22 Hz
OR
Cell 1: 11.14 Hz 12.61 Hz 13.79 Hz 17.26 Hz
Cell 2: 9.12 Hz 12.38 Hz 10.05 Hz 9.39 Hz
11.59 Hz 13.28 Hz 14.34 Hz 14.40 Hz
SR
Cell 1: 10.26 Hz 15.25 Hz 14.82 Hz 16.23 Hz
Cell 2: 13.66 Hz 8.29 Hz 7.27 Hz 5.87 Hz
7.12 Hz 6.28 Hz 7.25 Hz 7.92 Hz
Max
0 Hz
B
SC-CA1
*** T1-T2 T2-T3
Spatial correlation
1.0 0.8 0.6 0.4 0.2 0
EC OR SR
C
SC-CA2
*** T1-T2 T2-T3
Spatial correlation
1.0 0.8 0.6 0.4 0.2 0 −0.2
EC OR SR
D
RD-CA1
*** T1-T2 T2-T3
Rate difference
1.0 0.8 0.6 0.4 0.2 0
EC OR SR
E
RD-CA2
*** T1-T2 T2-T3
Rate difference
1.0 0.8 0.6 0.4 0.2 0
EC OR SR
F
RD-nonsocial zone-CA1
** T1-T2 T2-T3
Rate difference
1.0 0.8 0.6 0.4 0.2 0
EC OR SR
G
RD-nonsocial zone-CA2
*** T1-T2 T2-T3
Rate difference
1.0 0.8 0.6 0.4 0.2 0
EC OR SR
H
RD-Zone2-CA1
* T1-T2 T2-T3
Rate difference
1.0 0.8 0.6 0.4 0.2 0
EC OR SR
I
RD-Zone2-CA2
T1-T2 T2-T3
Rate difference
1.0 0.8 0.6 0.4 0.2 0
EC OR SR
J
Silhouette score
0.4 0.3 0.2 0.1 0
Peak and selected 0.4732 (K = 8)
2 3 4 5 6 7 8 9 10 11 12 13 14 15
Number of clusters (K)
K
K-means clustering
RMI in Zone 2
1.0 0.5 0 −0.5 −1.0
−1.0 −0.5 0 0.5 1.0
RMI in Zone 1
($Z1^{ST}$, $Z2^{ST}$)
(Z1+, $Z2^{ST}$)
(Z1−, $Z2^{ST}$)
($Z1^{ST}$, Z2+)
($Z1^{ST}$, Z2−)
(Z1+, Z2+)
(Z1+, Z2−)
(Z1−, Z2−)
Centroid

**Supplementary Fig. 3. CA1-CA2 representational changes during target relocation.**

**A.** Top: schematics of the Empty Cage (EC), Object Relocation (OR) and Social Relocation (SR) paradigms. Bottom: Representative firing-rate maps for three CA1 and three CA2 pyramidal neurons across T1–T4 in EC, OR and SR. Peak firing rates are indicated above each map.

**B, C.** SC for CA1 (**B**) and CA2 (**C**) place cells across the T1-T2 and T2-T3 trial pairs in the EC, OR, and SR conditions. Two-way mixed-design ANOVA, CA1: task, $F (2, 1472) = 2.747$, $P = 0.065$; relocation, $F (1, 1472) = 32.602$, $P < 0.001$; task × relocation interaction, $F (2, 1472) = 0.488$, $P = 0.614$. CA2: task, $F (2, 1020) = 2.410$, $P = 0.090$; relocation, $F (1, 1020) = 46.407$, $P < 0.001$; task × relocation, $F (2, 1020) = 0.169$, $P = 0.844$. Numbers of neurons: EC, CA1, $n = 301$; CA2, $n = 263$; OR, CA1, $n = 584$, CA2, $n = 408$; SR CA1, $n = 619$, CA2, $n = 372$.

**D, E.** Global RD for CA1 (**D**) and CA2 (**E**) neurons across the same trial pairs and conditions. CA1: task, $F (2, 1501) = 10.141$, $P < 0.001$; relocation, $F (1, 1501) = 20.672$, $P < 0.001$; task × relocation, $F (2, 1501) = 2.730$, $P = 0.066$. CA2: task, $F (2, 1040) = 0.165$, $P = 0.848$; relocation, $F (1, 1040) = 43.154$, $P < 0.001$; task × relocation, $F (2, 1040) = 0.506$, $P = 0.603$.

**F–I.** Local normalized RD in the nonsocial zone **(F, G)** and Zone 2 **(H, I)** for CA1 **(F, H)** and CA2 **(G, I)** across the same trial pairs and conditions. CA1 nonsocial-zone: task, $F (2, 1501) = 19.305$, $P < 0.001$; relocation, $F (1, 1501) = 9.779$, $P = 0.002$; task × relocation, $F (2, 1501) = 2.066$, $P = 0.127$. CA2 nonsocial-zone: task, $F (2, 1040) = 5.993$, $P = 0.003$; relocation, $F (1, 1040) = 153.874$, $P < 0.001$; task × relocation, $F (2, 1040) = 0.914$, $P = 0.401$. CA1 Zone 2: task, $F (2, 1501) = 0.305$, $P = 0.734$; relocation, $F (1, 1501) = 4.863$, $P = 0.028$; task × relocation, $F (2, 1501) = 1.922$, $P = 0.147$. CA2 Zone 2: task, $F (2, 1040) = 1.914$, $P = 0.148$; relocation, $F (1, 1040) = 3.348$, $P = 0.068$; task × relocation, $F (2, 1040) = 1.952$, $P = 0.143$.

**J.** Mean silhouette coefficients for k-means solutions with $k = 2–15$. The eight-cluster solution yielded the highest mean silhouette coefficient (0.4732) and was selected for subsequent analyses.

**K.** Two-dimensional distribution of all active pyramidal neurons pooled across CA1, CA2, and the EC, OR, and SR tasks, plotted by signed rate modulation index (RMI) in Zone 1 and Zone 2 across the T2–T3 transition. Each dot represents one neuron, colors indicate cluster assignments, and diamonds mark cluster centroids. RMI values saturate at ±1 when a cell fires in only one of the two trials within a zone.

Significance markers: *, $P < 0.05$; **, $P < 0.01$; ***, $P < 0.001$.

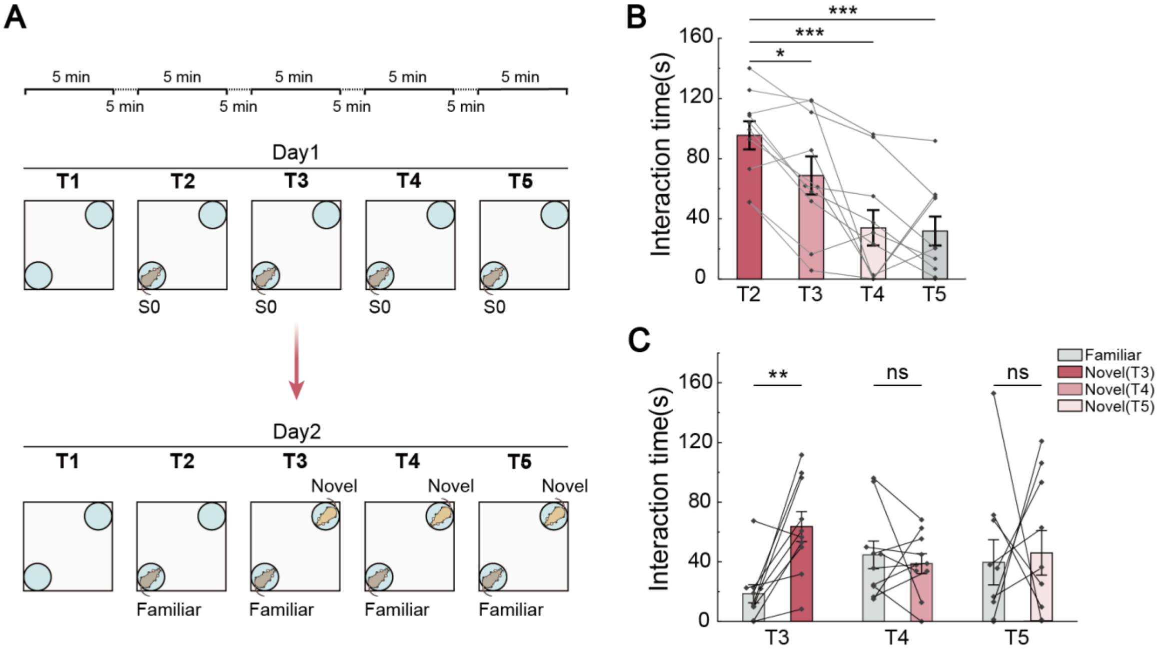


**Supplementary Fig. 4. Social habituation and novelty preference in an independent cohort of unimplanted rats.**

**A.** Schematics of the supplementary behavioral paradigms. Top: On Day 1, social habituation was assessed across five trials. T1 was an empty-cage session for arena habituation, after which the same conspecific, S0, was presented in T2–T5. Bottom: On Day 2, social novelty preference was assessed. Following an empty-cage session in T1, S0 was reintroduced in T2. In T3–T5, a novel conspecific was presented alongside the familiar S0. All trials lasted 5 min and were separated by 5-min intertrial intervals.

**B.** Total interaction time with S0 across T2–T5 of the Day 1 social-habituation task. Interaction time decreased across repeated presentations. One-way repeated-measures ANOVA, 10 rats, $F (3, 27) = 16.69$, $P < 0.001$.

**C.** Interaction times with the familiar and novel conspecifics across T3–T5 of the Day 2 novelty-preference task. Rats interacted longer with the novel conspecific in T3, whereas no significant preference was detected in T4 or T5. Paired *t* tests, T3, $t = 3.918$, $P = 0.004$; T4, $t = 0.5351$, $P = 0.6055$; T5, $t = 0.2305$, $P = 0.823$.

Significance markers: *, $P < 0.05$; **, $P < 0.01$; ***, $P < 0.001$; ns: not significant.

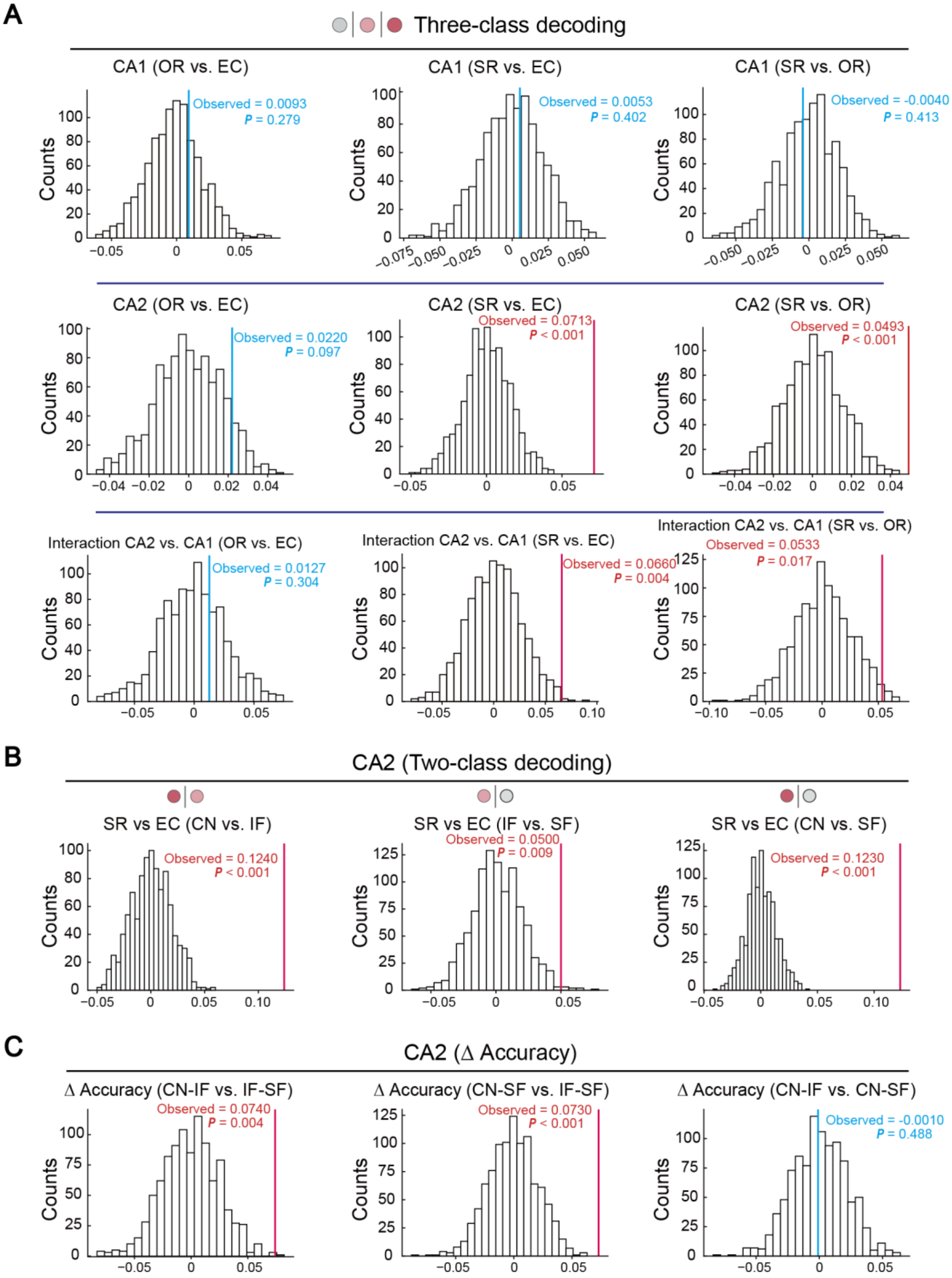


A
Three-class decoding

CA1 (OR vs. EC)
Observed = 0.0093
P = 0.279
Counts
0 20 40 60 80 100
−0.05 0 0.05

CA1 (SR vs. EC)
Observed = 0.0053
P = 0.402
Counts
0 20 40 60 80 100
−0.075 −0.050 −0.025 0 0.025 0.050

CA1 (SR vs. OR)
Observed = -0.0040
P = 0.413
Counts
0 20 40 60 80 100
−0.050 −0.025 0 0.025 0.050

CA2 (OR vs. EC)
Observed = 0.0220
P = 0.097
Counts
0 20 40 60 80 100
−0.04 −0.02 0 0.02 0.04

CA2 (SR vs. EC)
Observed = 0.0713
P < 0.001
Counts
0 20 40 60 80 100
−0.05 0 0.05

CA2 (SR vs. OR)
Observed = 0.0493
P < 0.001
Counts
0 20 40 60 80 100
−0.04 −0.02 0 0.02 0.04

Interaction CA2 vs. CA1 (OR vs. EC)
Observed = 0.0127
P = 0.304
Counts
0 20 40 60 80 100
−0.05 0 0.05

Interaction CA2 vs. CA1 (SR vs. EC)
Observed = 0.0660
P = 0.004
Counts
0 20 40 60 80 100
−0.05 0 0.05 0.10

Interaction CA2 vs. CA1 (SR vs. OR)
Observed = 0.0533
P = 0.017
Counts
0 25 50 75 100 125
−0.10 −0.05 0 0.05

B
CA2 (Two-class decoding)

SR vs EC (CN vs. IF)
Observed = 0.1240
P < 0.001
Counts
0 20 40 60 80 100
−0.05 0 0.05 0.10

SR vs EC (IF vs. SF)
Observed = 0.0500
P = 0.009
Counts
0 25 50 75 100 125
−0.05 0 0.05

SR vs EC (CN vs. SF)
Observed = 0.1230
P < 0.001
Counts
0 25 50 75 100 125
−0.05 0 0.05 0.10

C
CA2 (Δ Accuracy)

Δ Accuracy (CN-IF vs. IF-SF)
Observed = 0.0740
P = 0.004
Counts
0 25 50 75 100
−0.05 0 0.05

Δ Accuracy (CN-SF vs. IF-SF)
Observed = 0.0730
P < 0.001
Counts
0 25 50 75 100 125
−0.05 0 0.05

Δ Accuracy (CN-IF vs. CN-SF)
Observed = -0.0010
P = 0.488
Counts
0 25 50 75 100
−0.05 0 0.05

**Supplementary Fig. 5. Permutation null distributions for familiarity decoding in the SR task.**

Null distributions were generated using neuron-assignment permutation tests with 1,000 iterations. Red and blue vertical lines indicate the observed test statistics, and the corresponding permutation $P$ values are shown within each panel.

**A.** Null distributions for three-class familiarity decoding. Histograms show the decoding-accuracy differences for OR vs. EC, SR vs. EC, and SR vs. OR in CA1 and CA2, together with the corresponding subregion-by-condition interaction contrasts.

**B.** Null distributions for pairwise binary CA2 decoding of completely novel (CN), initially familiar (IF), and session familiar (SF) states. Red and blue lines indicate the observed decoding gains in SR relative to the matched EC baseline for CN vs. IF, IF vs. SF, and CN vs. SF.

**C.** Null distributions for comparisons of pairwise decoding gains (ΔAccuracy) in CA2. Red and blue lines indicate the observed differences between ΔCN-IF and ΔIF-SF, between ΔCN-SF and ΔIF-SF, and between ΔCN-IF and ΔCN-SF.

Numbers of neurons: CA1, EC, $n = 89$; OR, $n = 81$; SR, $n = 317$; CA2, EC, $n = 83$; OR, $n = 80$; SR, $n = 198$.

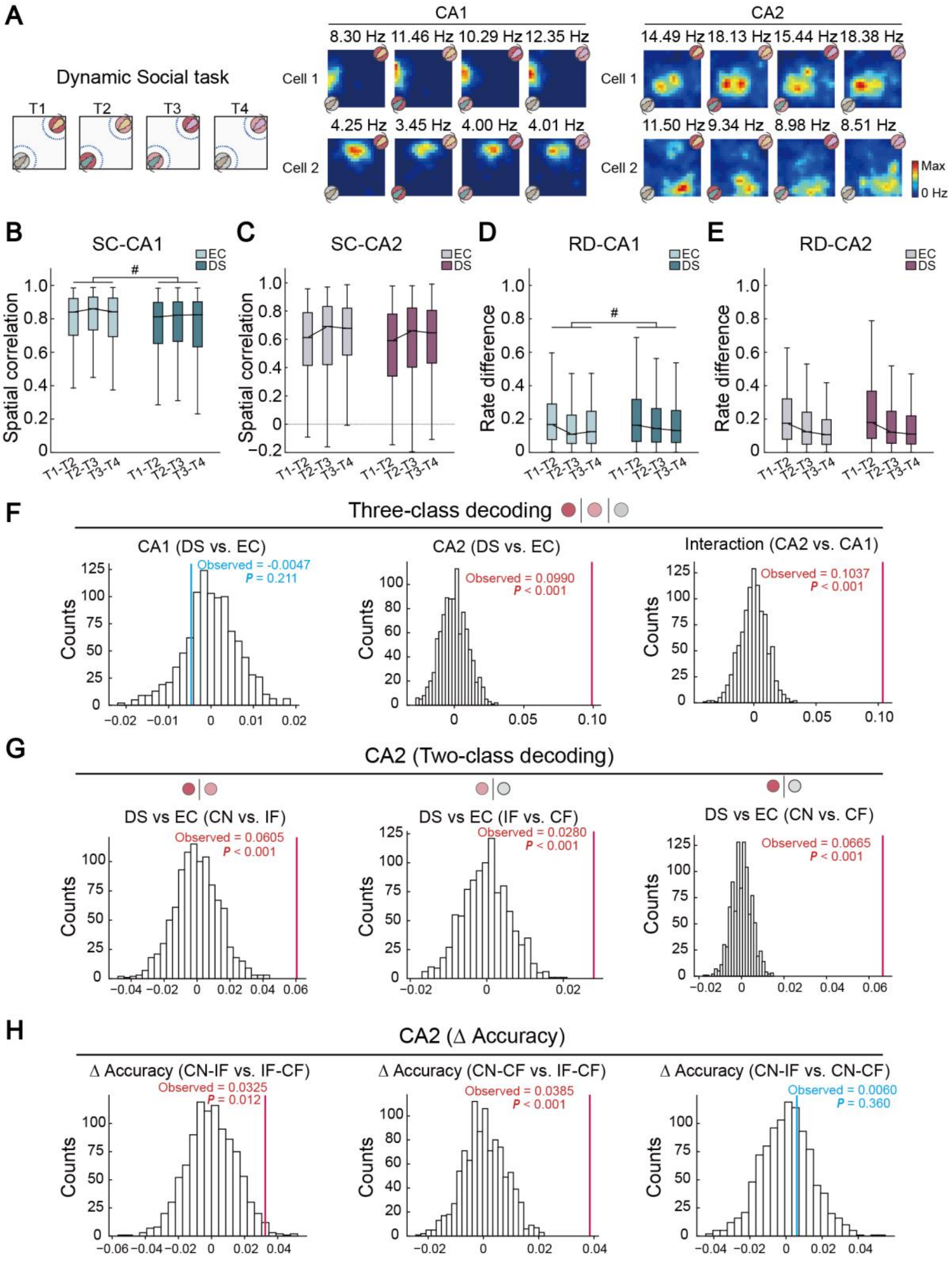

A
Dynamic Social task
T1 T2 T3 T4
CA1
Cell 1
8.30 Hz 11.46 Hz 10.29 Hz 12.35 Hz
Cell 2
4.25 Hz 3.45 Hz 4.00 Hz 4.01 Hz
CA2
Cell 1
14.49 Hz 18.13 Hz 15.44 Hz 18.38 Hz
Cell 2
11.50 Hz 9.34 Hz 8.98 Hz 8.51 Hz
Max
0 Hz
B
SC-CA1
EC
DS
#
Spatial correlation
1.0 0.8 0.6 0.4 0.2 0
T1-T2 T2-T3 T3-T4 T1-T2 T2-T3 T3-T4
C
SC-CA2
EC
DS
Spatial correlation
1.0 0.8 0.6 0.4 0.2 0 −0.2
T1-T2 T2-T3 T3-T4 T1-T2 T2-T3 T3-T4
D
RD-CA1
EC
DS
#
Rate difference
1.0 0.8 0.6 0.4 0.2 0
T1-T2 T2-T3 T3-T4 T1-T2 T2-T3 T3-T4
E
RD-CA2
EC
DS
Rate difference
1.0 0.8 0.6 0.4 0.2 0
T1-T2 T2-T3 T3-T4 T1-T2 T2-T3 T3-T4
F
Three-class decoding
CA1 (DS vs. EC)
Observed = -0.0047
P = 0.211
Counts
125 100 75 50 25 0
−0.02 −0.01 0 0.01 0.02
CA2 (DS vs. EC)
Observed = 0.0990
P < 0.001
Counts
100 80 60 40 20 0
0 0.05 0.10
Interaction (CA2 vs. CA1)
Observed = 0.1037
P < 0.001
Counts
125 100 75 50 25 0
0 0.05 0.10
G
CA2 (Two-class decoding)
DS vs EC (CN vs. IF)
Observed = 0.0605
P < 0.001
Counts
100 75 50 25 0
−0.04 −0.02 0 0.02 0.04 0.06
DS vs EC (IF vs. CF)
Observed = 0.0280
P < 0.001
Counts
125 100 75 50 25 0
−0.02 0 0.02
DS vs EC (CN vs. CF)
Observed = 0.0665
P < 0.001
Counts
125 100 75 50 25 0
−0.02 0 0.02 0.04 0.06
H
CA2 (Δ Accuracy)
Δ Accuracy (CN-IF vs. IF-CF)
Observed = 0.0325
P = 0.012
Counts
100 75 50 25 0
−0.06 −0.04 −0.02 0 0.02 0.04
Δ Accuracy (CN-CF vs. IF-CF)
Observed = 0.0385
P < 0.001
Counts
100 80 60 40 20 0
−0.02 0 0.02 0.04
Δ Accuracy (CN-IF vs. CN-CF)
Observed = 0.0060
P = 0.360
Counts
100 75 50 25 0
−0.04 −0.02 0 0.02 0.04

**Supplementary Fig. 6. Global representations and permutation analyses of familiarity decoding in the dynamic social task.**

**A.** Left: schematic of the Dynamic Social (DS) task. Right: representative spatial firing-rate maps of two CA1 and two CA2 pyramidal neurons across T1–T4 in DS. Peak firing rates are indicated above each map.

**B, C.** Global SC for CA1 (**B**) and CA2 (**C**) neurons across consecutive trial pairs (T1-T2, T2-T3, and T3-T4) under EC and DS conditions. Two-way mixed-design ANOVA, CA1: task, $F (1, 769) = 5.972$, $P = 0.015$; trial pair, $F (2, 1538) = 5.302$, $P = 0.005$; task × trial pair interaction, $F (2, 1538) = 0.275$, $P = 0.760$. CA2: task, $F (1, 617) = 1.669$, $P = 0.197$; trial pair, $F (2, 1234) = 19.549$, $P < 0.001$; task × trial pair, $F (2, 1234) = 0.047$, $P = 0.954$. Numbers of neurons: EC, CA1, $n = 301$; CA2, $n = 263$; DS CA1, $n = 567$, CA2, $n = 429$.

**D, E.** Global RD for CA1 (**D**) and CA2 (**E**) neurons across the same trial pairs and conditions. CA1: task, $F (1, 866) = 1.859$, $P = 0.173$; trial pair, $F (2, 1732) = 14.492$, $P < 0.001$; task × trial pair, $F (2, 1732) = 1.511$, $P = 0.221$. CA2: task, $F (1, 690) = 4.591$, $P = 0.033$; trial pair, $F (2, 1380) = 39.175$, $P < 0.001$; task × trial pair, $F (2, 1380) = 0.368$, $P = 0.692$.

**F–H.** Null distributions were generated using neuron-assignment permutation tests with 1,000 iterations. Red and blue vertical lines indicate the observed test statistics, and the corresponding permutation $P$ values are shown within each panel. Numbers of neurons: CA1, EC, $n = 214$; DS, $n = 370$; CA2, EC, $n = 145$; DS, $n = 140$.

**F.** Null distributions for three-class familiarity decoding. Histograms show the decoding-accuracy differences between DS and EC conditions for CA1 and CA2, together with the subregion-by-condition interaction contrast.

**G.** Null distributions for pairwise binary CA2 decoding of CN, IF, and CF states. Red and blue lines indicate the observed decoding gains in DS relative to the matched EC baseline for CN vs. IF, IF vs. CF, and CN vs. CF.

**H.** Null distributions for comparisons of pairwise decoding gains (ΔAccuracy) in CA2. Red and blue lines indicate the observed differences between ΔCN-IF and ΔIF-CF, between ΔCN-CF and ΔIF-CF, and between ΔCN-IF and ΔCN-CF.

Significance markers: between-group: $^{\#}$, $P < 0.05$.
